# ATF4 influences endoplasmic reticulum dilation and mitochondria-ER contact distance in response to DRP1 loss in skeletal muscle

**DOI:** 10.64898/2026.11.30.770280

**Authors:** Claude F. Albritton, Joyonna Gamble-George, Andrea G. Marshall, Prasanna Katti, Edgar Garza Lopez, Kit Neikirk, Bret C. Mobley, Dao-Fu Dai, Chandravanu Dash, Estevao Scudese, Fabiana Scartoni, Matheus Baffi, Annet Kirabo, Amber Crabtree, Ronald McMillan, Antentor O. Hinton

## Abstract

It remains unclear how loss of dynamin-related protein 1 (DRP1), which drives mitochondrial division, reshapes the endoplasmic reticulum (ER) in skeletal muscle. We asked whether activating transcription factor 4 (ATF4), a stress-responsive protein, could contribute to this remodeling. ER tubules mark sites of mitochondrial division (fission), reflecting the coordination between the two organelles that helps maintain their architecture and intracellular signaling. We used electron microscopy and quantitative three-dimensional organelle reconstruction to measure changes in mitochondrial and ER architecture and in the contacts between them. In mouse skeletal muscle, DRP1 loss elongated mitochondria, increased their volume, reduced their number, and remodeled cristae. The ER expanded, contacts with mitochondria lengthened and spanned a greater fraction of each organelle’s membrane surface, and the gap between opposing membranes widened. Transcripts encoding ATF4, ER stress sensors, and contact site proteins also increased after DRP1 loss. Extracellular flux measurements showed that *Dnm1l* (DRP1) silencing increased spare respiratory capacity, ATP-linked respiration, and proton leak in cultured myotubes, with no detectable change in glycolytic measures. In *Drosophila* flight muscle, ATF4 overexpression enlarged mitochondria, increased ER network length and volume, and shortened ER-mitochondria contacts. *Atf4* knockdown fragmented mitochondria and altered ER organization. Chromatin immunoprecipitation followed by sequencing (ChIP-seq) detected ATF4-associated signals at genes involved in ER membrane shaping and fusion, calcium handling, proteostasis, and interorganelle tethering. These findings suggest that ATF4 is a regulator of ER architecture and support a model in which ATF4 contributes to remodeling the ER-mitochondria interface in response to DRP1 loss in skeletal muscle.

**One Sentence Summary:** DRP1 loss reshapes the endoplasmic reticulum in skeletal muscle, and ATF4 modulates its shape and contacts with mitochondria.

## INTRODUCTION

Mitochondria and the endoplasmic reticulum (ER) form interconnected networks that coordinate metabolism, calcium signaling, lipid transfer, and organelle quality control (*1*, *2*). At membrane contact sites, the two organelles come within tens of nanometers of one another without membrane fusion (*3*). The ER forms a continuous network of tubules, sheets, and three-way junctions that remodels as cellular demands change (*4*). Reticulons and related membrane-shaping proteins help organize ER tubules and sheets (*5–7*), atlastin GTPases mediate homotypic fusion of ER tubules (*8*, *9*), and lunapark stabilizes nascent three-way junctions (*10*). The mitochondrial network is likewise remodeled through cycles of fusion and fission (*11*).

Although the molecular determinants of ER morphology have been extensively characterized, how cellular stress signaling influences ER architectural plasticity in different tissues and physiological conditions remains unclear. In mouse liver, fasting remodels ER architecture and increases contacts between rough ER sheets and mitochondria primarily in periportal and mid-lobular hepatocytes (*12*). Obesity alters hepatic ER architecture and blunts this fasting-induced increase in contacts (*12–14*). In skeletal muscle, studies of the specialized ER, termed the sarcoplasmic reticulum (SR), have established its role in calcium homeostasis and excitation-contraction coupling and described its contacts with mitochondria near triads (*15*). Prior research in other systems has connected ER remodeling to stress signaling. In yeast, ER membrane expansion accompanies the unfolded protein response (UPR) and can alleviate ER stress independently of that response (*16*, *17*). During acute stress, the UPR sensor protein kinase R-like ER kinase (PERK) coordinates ER redistribution with changes in the microtubule network (*18*). ER expansion also accompanied activating transcription factor 6α (ATF6α) activation in obstructed bladder smooth muscle (*19*) and was observed in osteoblasts after skeletal unloading (*20*).

Mitochondrial fission is one process that takes place at the ER-mitochondria interface. It depends on dynamin-related protein 1 (DRP1), a cytosolic GTPase recruited to the mitochondrial outer membrane, where it oligomerizes and constricts the organelle (*21*, *22*). Fission helps govern mitochondrial distribution, quality control, and metabolic adaptation (*23*). ER tubules wrap prospective division sites before DRP1 arrives (*24*), and ER-associated actin polymerization helps initiate mitochondrial constriction at these sites (*25*). DRP1 can also promote ER tubulation independently of its GTPase activity, providing a second connection between DRP1 and ER organization (*26*).

Loss of DRP1 elongates mitochondria and alters the organization of the mitochondrial network in skeletal muscle (*27*). In an inducible model of DRP1 deficiency in adult mouse skeletal muscle, Correia et al. reported induction of activating transcription factor 4 (ATF4) and its downstream targets, increased insulin sensitivity, and resistance to diet-induced obesity.

Mitochondrial morphology and respiratory capacity were preserved in that model (*28*). Given the roles of DRP1 in mitochondrial fission and ER tubulation, its loss could also alter ER membrane organization and the geometry of contacts involved in calcium transfer and lipid exchange. Whether the ER undergoes coordinated remodeling after DRP1 loss in skeletal muscle remains unresolved.

The induction of activating transcription factor 4 (ATF4) after DRP1 loss suggests a relationship between mitochondrial fission and the integrated stress response (ISR). The integrated stress response (ISR) helps cells adapt to mitochondrial dysfunction, ER stress, and nutrient limitation (*29*). During ER stress, protein kinase R-like endoplasmic reticulum kinase (PERK) phosphorylates the α subunit of eukaryotic initiation factor 2 (eIF2 alpha), favoring translation of ATF4, which regulates genes involved in amino acid metabolism, redox balance, and proteostasis (*29*, *30*). Mitochondrial dysfunction can also induce ATF4 (*31*). In skeletal muscle, ATF4 contributes to atrophy during fasting, aging, and immobilization (*32*). In fibers of the tibialis anterior, a skeletal muscle in the mouse hindlimb, ATF4 forms a heterodimer with CCAAT/enhancer-binding protein β (C/EBPβ) to activate *Gadd45a*, which promotes muscle atrophy (*33*, *34*). During limb immobilization, ATF4 and the tumor suppressor p53 induce expression of the cyclin-dependent kinase inhibitor p21, which also contributes to skeletal muscle atrophy (*32*, *35*).

Evidence from skeletal muscle also implicates ATF4 in organelle organization. Its role in ER/SR architecture and plasticity remains unclear. In skeletal muscle models, reducing ATF4 expression prevented the tightening of ER-mitochondria contacts after depletion of the mitochondrial fusion protein optic atrophy 1 (OPA1) (*36*). Recent studies have associated ATF4 with mitochondrial elongation and nanotunnel formation (*37*) and with transcriptional and structural changes in aging skeletal muscle (*38*). Whether ATF4 contributes to ER/SR tubule and cisternal organization, network connectivity, and contact geometry after disruption of mitochondrial fission remains unclear. It is also unknown how this remodeling affects muscle adaptation during acute stress or dysfunction during sustained ISR activation.

Here, we show that loss of DRP1 remodels the ER and its contacts with mitochondria in skeletal muscle. Quantitative three-dimensional reconstructions (*39*) showed that the ER expanded in DRP1-deficient mouse muscle, with longer ER-mitochondria contacts and greater separation between the opposing membranes. *Atf4* mRNA increased after DRP1 loss in mouse muscle, and *crc* mRNA, which encodes the fly ATF4 ortholog, increased after *Drp1* knockdown in *Drosophila* flight muscle. Overexpression of *crc* expanded the ER network and shortened its contacts with mitochondria. Knockdown altered ER organization and yielded more numerous, less elongated mitochondria. Finally, ATF4 chromatin immunoprecipitation sequencing (ChIP-seq) from ER-stressed mouse embryonic fibroblasts identified candidate regulatory regions near *Dnm1l* and *Mff* and near genes involved in ER membrane shaping, calcium homeostasis, proteostasis, and organelle contacts. These findings suggest that ATF4 can remodel the ER-mitochondria interface in muscle and may contribute to the structural response to impaired mitochondrial fission.

## RESULTS

### Loss of DRP1 Elevates *Atf4* and Remodels Mitochondrial Ultrastructure

To determine how mitochondrial fission shapes organelle architecture, we disrupted dynamin-related protein 1 (DRP1) in skeletal muscle and confirmed DRP1 loss by immunoblot. *Dnm1l* (DRP1) transcript abundance fell in parallel, and *Atf4* transcript rose in the same samples. We also probed glucose-regulated protein 78 (GRP78) and fibroblast growth factor 21 (FGF21), two proteins induced during mitochondrial and ER stress (Fig. 1A-B, E-F). Blocking mitochondrial fission therefore coincided with an ATF4-associated transcriptional response. The increase in *Atf4* mRNA prompted us to ask whether ATF4 contributes to the structural changes that accompany DRP1 loss.

**Fig 1.**
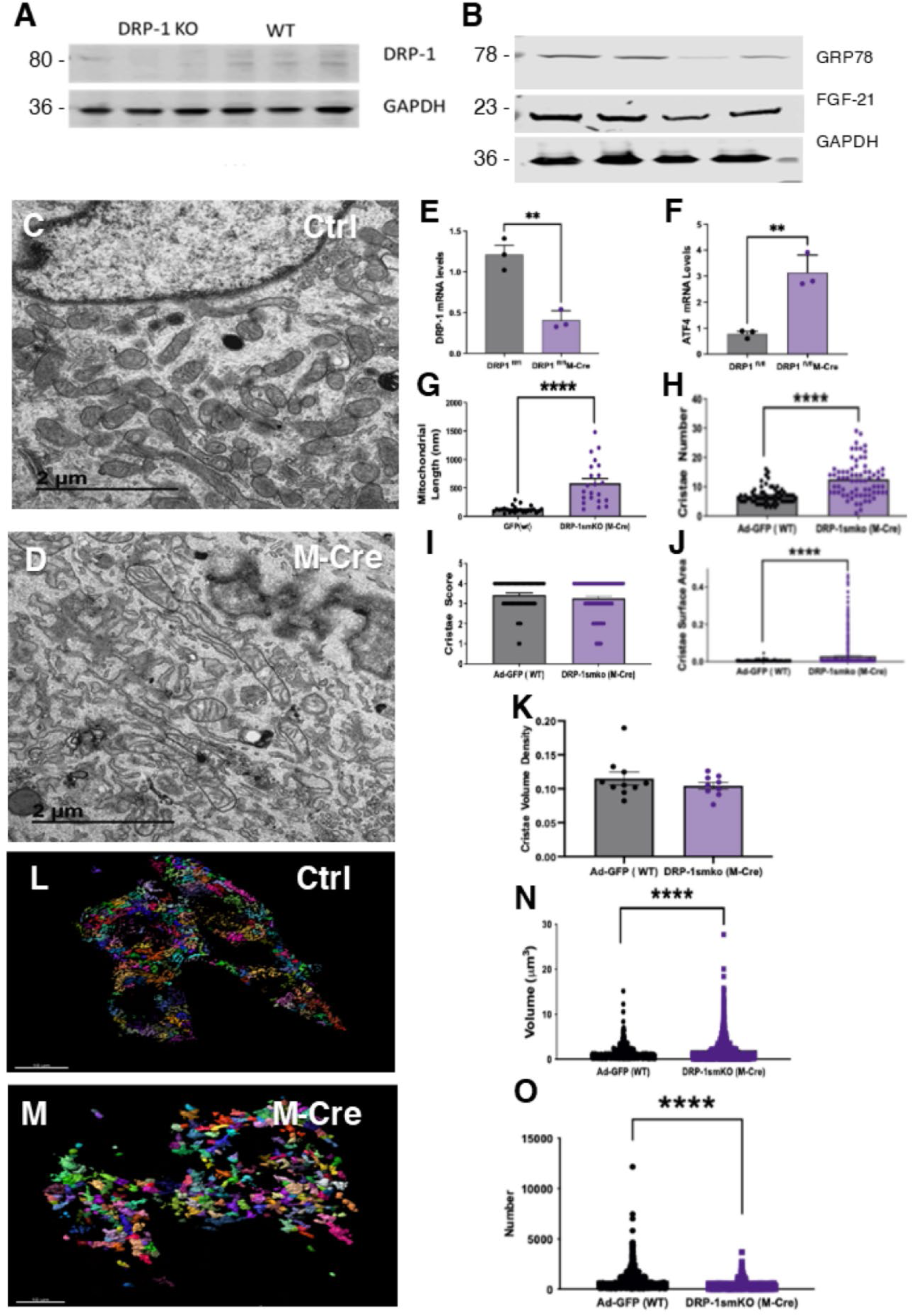
Loss of DRP1 increases ATF4 and remodels mitochondrial ultrastructure. (**A**) Immunoblot of DRP1 in DRP1 knockout and wild-type (WT) samples, with GAPDH as loading control. (**B**) Immunoblots of glucose-regulated protein 78 (GRP78) and fibroblast growth factor 21 (FGF21), with GAPDH as loading control. (**C, D**) Transmission electron micrographs of mitochondria in control (C) and muscle-specific *Dnm1l* (DRP1) knockout (D) muscle. Scale bars, 2 µm. (**E, F**) *Dnm1l* (DRP1; E) and *Atf4* (F) mRNA in DRP1^fl/fl^ and DRP1^fl/fl^; *myogenin-Cre* (M-Cre) muscle. *Dnm1l* (DRP1) deletion lowers *Dnm1l* (DRP1) transcript and raises *Atf4*. (**G**) Mitochondrial length, increased after *Dnm1l* (DRP1) deletion. (**H-K**) Cristae number (H), cristae score (I), cristae surface area (J), and cristae volume density (K). Cristae number and surface area increase; score and volume density are unchanged. (**L, M**) Three-dimensional reconstructions of mitochondria in control (L) and DRP1-deficient (M) muscle, with individual organelles pseudocolored. (**N, O**) Reconstructed mitochondrial volume (N) and number (O). *Dnm1l* (DRP1) deletion raises volume and lowers number. Data are mean ± SEM. For (G-K), (N) and (O), *n* = 3 independent biological replicates per group, with at least 10 cells or myofibers examined per replicate and 10 to 20 mitochondria evaluated per cell. Transcript abundance was normalized to *Gapdh* and is expressed as fold change relative to control, with each condition run in technical triplicate. Transcript levels in (E) and (F) and the morphometric measurements in (G-J), (N), and (O) were compared by unpaired Student’s *t* test, and the comparison in (K) by Mann-Whitney test. Points in (G-K) represent individual mitochondria and points in (N) and (O) individual reconstructed mitochondria, not individual animals. \*\**P* < 0.01; \*\*\*\**P* < 0.0001.

We next examined mitochondrial ultrastructure by transmission electron microscopy. Control mitochondria were compact, with cristae resolved against the surrounding cytoplasm. DRP1-deficient muscle contained elongated mitochondria that extended well beyond control dimensions, and mitochondrial length increased accordingly (Fig. 1C-D, G). Cristae number and surface area both increased, whereas cristae score and cristae volume density were unchanged (Fig. 1H-K). Thus, mitochondrial elongation was accompanied by selective remodeling of the inner membrane rather than a uniform shift across every cristae measurement.

Three-dimensional reconstruction showed how these changes affected the network. Control muscle contained many separate mitochondria distributed throughout the myofibrillar space. DRP1-deficient muscle contained fewer, larger mitochondria, with increased mitochondrial volume and reduced mitochondrial number (Fig. 1L-O). The network shifted toward fewer, larger organelles, as expected when mitochondrial fission is blocked, and ATF4 induction accompanied that shift. Because mitochondria and the ER are structurally coupled, we next asked whether the ER also changed after DRP1 loss.

### DRP1 Deficiency Expands the ER and Alters Contact-Site Geometry

To determine whether loss of DRP1 also affects ER architecture, we examined ER morphology and ER-mitochondria contact sites (MERCs) in the same muscle. ER tubules mark prospective fission sites and help initiate constriction, raising the question of whether the ER itself changes when fission is impaired. In control muscle, ER membranes lay close to compact mitochondrial surfaces. In DRP1 knockout muscle, the ER appeared expanded and dilated around elongated mitochondria, and CRISPR-mediated DRP1 disruption produced comparable changes in an independent model (Fig. 2A-D). ER area increased after DRP1 deletion (Fig. 2E).

**Fig 2.**
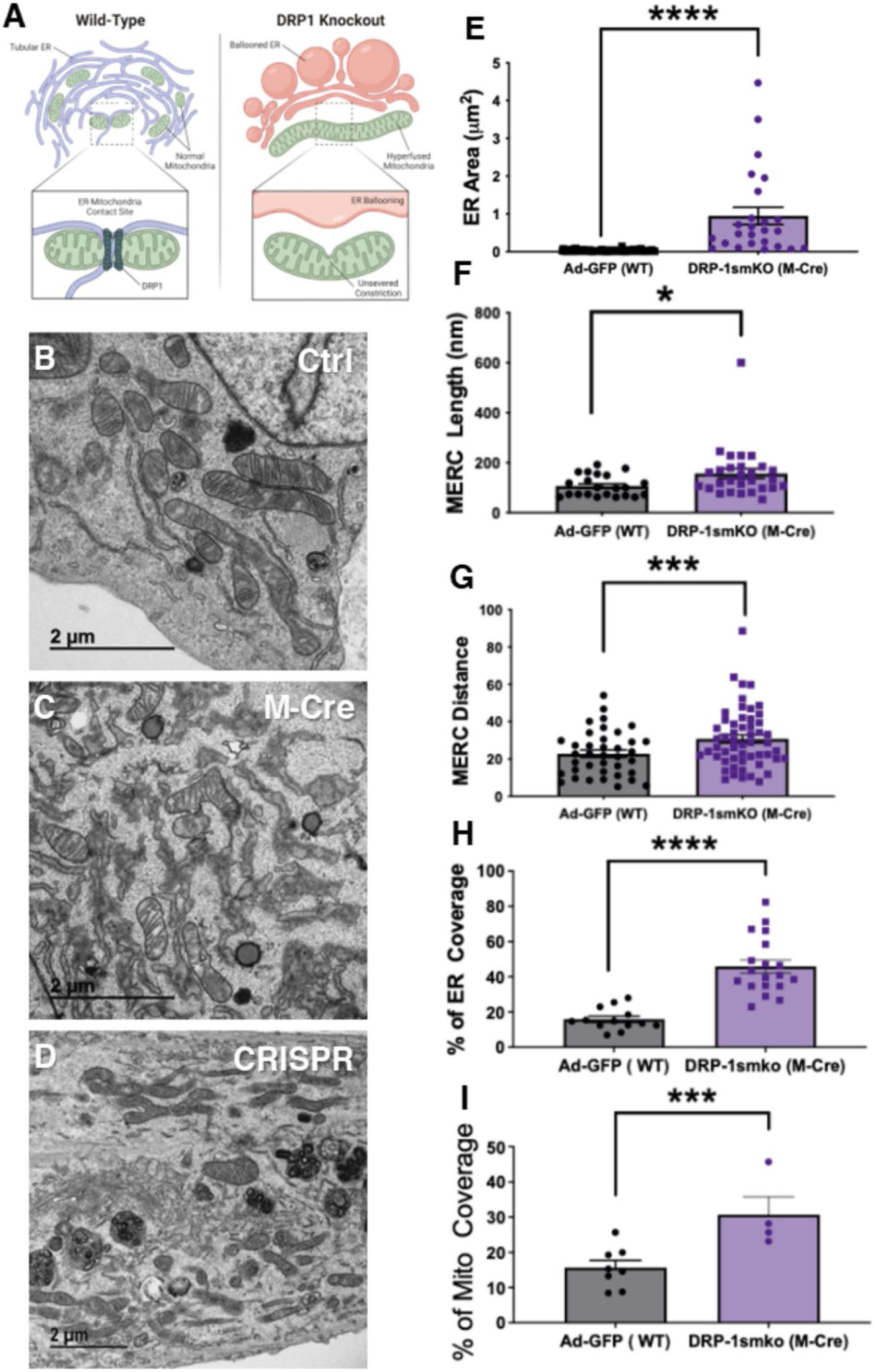
DRP1 deficiency expands the ER and alters contact-site geometry. (**A**) Schematic of the relationship between DRP1-dependent fission, ER architecture, and ER-mitochondria contact sites. Under physiological conditions DRP1 constricts mitochondria at ER contacts; after DRP1 loss the ER expands around elongated mitochondria. (**B-D**) Transmission electron micrographs of mitochondria and ER in control (B), muscle-specific DRP1 knockout (C), and CRISPR-disrupted DRP1 (D) conditions. Scale bars, 2 µm. (**E**) ER area, increased after DRP1 deletion. (**F**) ER-mitochondria contact length, increased after *Dnm1l* (DRP1) deletion. (**G**) Distance between opposing ER and mitochondrial membranes, increased after *Dnm1l* (DRP1) deletion. (**H**) Percentage of ER membrane in contact with mitochondria, increased after *Dnm1l* (DRP1) deletion. (**I**) Percentage of mitochondrial membrane in contact with ER, also increased. Data are mean ± SEM, compared by unpaired Student’s *t* test. For (E-I), *n* = 3 independent biological replicates per group, with at least 10 cells or myofibers examined per replicate and 10 to 20 mitochondria evaluated per cell. Points represent individual mitochondria or individual contact sites, not individual animals. \**P* < 0.05; \*\*\**P* < 0.001; \*\*\*\**P* < 0.0001.

We then measured the interface itself. MERC length increased in DRP1-deficient muscle (Fig. 2F); thus, the regions of close apposition were longer. The distance between opposing ER and mitochondrial membranes also increased (Fig. 2G). Accordingly, longer contacts were accompanied by wider membrane gaps, indicating that DRP1 loss changes the geometry of these interfaces rather than simply drawing the two organelles together.

The fraction of ER membrane in contact with mitochondria rose, as did the fraction of mitochondrial membrane engaged with ER (Fig. 2I). The two organelles therefore shared a more extensive interface with a wider membrane gap. Since *Atf4* transcript abundance was already elevated in these samples, we next asked which other transcriptional changes accompanied this remodeling.

### Blocking fission induces fusion, stress, and contact-site transcripts

Having found structural changes in both organelles, we asked which changes in transcriptional programs accompanied them. *Dnm1l* transcript abundance was lower in knockout muscle, as expected. Transcripts encoding the outer membrane fusion regulators mitofusin 1 (*Mfn1*) and mitofusin 2 (*Mfn2*) both increased, as did *Opa1* mRNA. OPA1 mediates inner membrane fusion and cristae organization. Transcripts encoding peroxisome proliferator-activated receptor gamma coactivator 1α (*Ppargc1a*) and FGF21 (*Fgf21*) also increased (Fig. 3A-F). These changes in transcript abundance accompanied the mitochondrial elongation and enlargement we measured.

**Fig 3.**
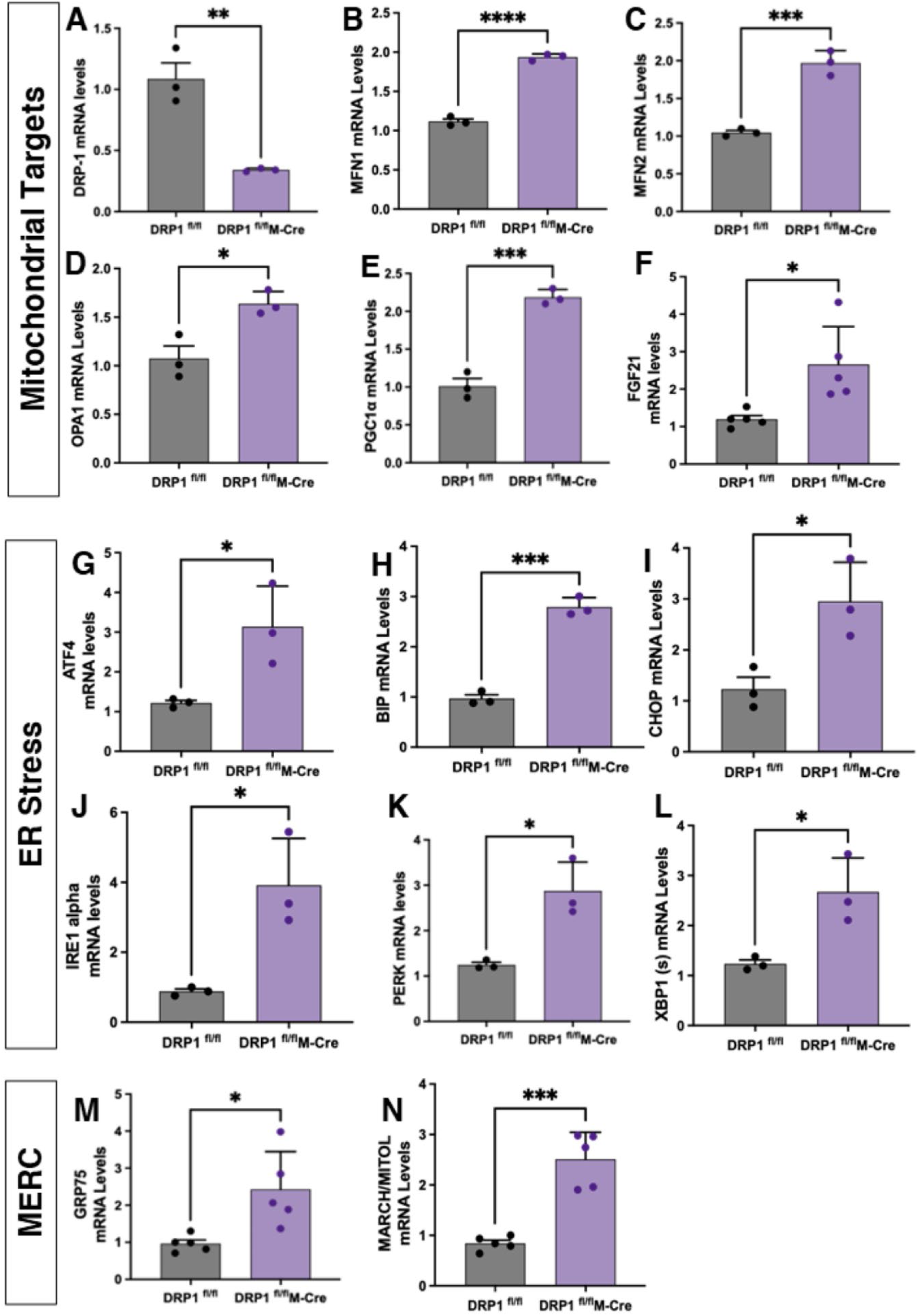
Loss of DRP1 remodels transcription of mitochondrial dynamics, ER stress, and contact-site genes. RT-qPCR in DRP1^fl/fl^ and DRP1^fl/fl^; *myogenin-Cre* (M-Cre) muscle. (**A-F**) Mitochondrial dynamics and stress genes: *Dnm1l* (DRP1; A) falls, while mitofusin 1 (*Mfn1*; B), mitofusin 2 (*Mfn2*; C), optic atrophy 1 (*Opa1*; D), *Ppargc1a* (PGC1 alpha; E), and *Fgf21* (F) all rise. (**G-L**) ER stress and unfolded protein response genes: *Atf4* (G), BiP/GRP78 (H), *Ddit3* (CHOP; I), *Ern1* (IRE1 alpha; J), *Eif2ak3* (PERK; K), and spliced *Xbp1* (L) all rise. (**M, N**) Contact-site genes: *Hspa5* (BiP/GRP78; M) and *Marchf5* (MARCH5/MITOL; N) both rise. *n* = 3 biological replicates per genotype for (A-E) and (G-L) and *n* = 5 biological replicates per genotype for (F), (M), and (N). Each point represents one biological replicate. Data are mean ± SEM with individual points, compared by unpaired Student’s *t* test. Transcript abundance was normalized to *Gapdh* and is expressed as fold change relative to control, with each condition run in technical triplicate. \**P* < 0.05; \*\**P* < 0.01; \*\*\**P* < 0.001; \*\*\*\**P* < 0.0001.

ER stress-related transcripts also increased. *Atf4* mRNA increased along with transcripts encoding binding immunoglobulin protein (BiP/GRP78, *Hspa5*) and C/EBP homologous protein (CHOP, *Ddit3*). Transcripts encoding the proximal sensors inositol-requiring enzyme 1α (IRE1α, *Ern1*) and protein kinase R-like ER kinase (PERK, *Eif2ak3*) also increased, as did spliced *Xbp1* mRNA (Fig. 3G-L). These changes extended across several components of the unfolded protein response. Since these are transcript measurements, and the relative activation of these pathways at the protein level remained unanswered.

We then measured transcripts encoding contact-site proteins. *Hspa9* mRNA increased after DRP1 deletion, as did *Marchf5* mRNA (Fig. 3M-N). *Hspa9* encodes glucose-regulated protein 75 (GRP75), the chaperone that links the IP_3_ receptor to the voltage-dependent anion channel during calcium transfer. *Marchf5* encodes the mitochondrial ubiquitin ligase MARCH5/MITOL. These increases in transcript abundance accompanied the longer contacts and greater membrane coverage we measured, although higher transcript abundance does not by itself mean tighter functional coupling. The increase in *Atf4* mRNA provided a readout of stress-associated transcription and prompted us to ask whether ATF4 also contributes to remodeling the ER and mitochondria.

### DRP1 depletion shifts respiration and raises oxidation without changing glycolysis

To determine whether the structural and transcriptional changes extended to bioenergetics, we measured oxygen consumption rate (OCR) and extracellular acidification rate (ECAR) in DRP1-silenced cells by extracellular flux analysis (Fig. 4A-B). Spare respiratory capacity, proton leak-associated respiration, and ATP-linked respiration increased after DRP1 silencing. Basal respiration was unchanged, and maximal respiration was numerically higher but did not differ significantly between groups (Fig. 4C-G). Respiration therefore changed selectively after DRP1 loss. The reserve widened and both coupled and uncoupled oxygen consumption rose, without a uniform shift across every parameter. Glycolysis, glycolytic capacity, glycolytic reserve, and glycolytic reserve capacity showed no detectable differences between groups (Fig. 4H-K). Under these conditions, the cells adjusted mitochondrial oxygen handling without a detectable shift toward glycolytic ATP production.

**Fig 4.**
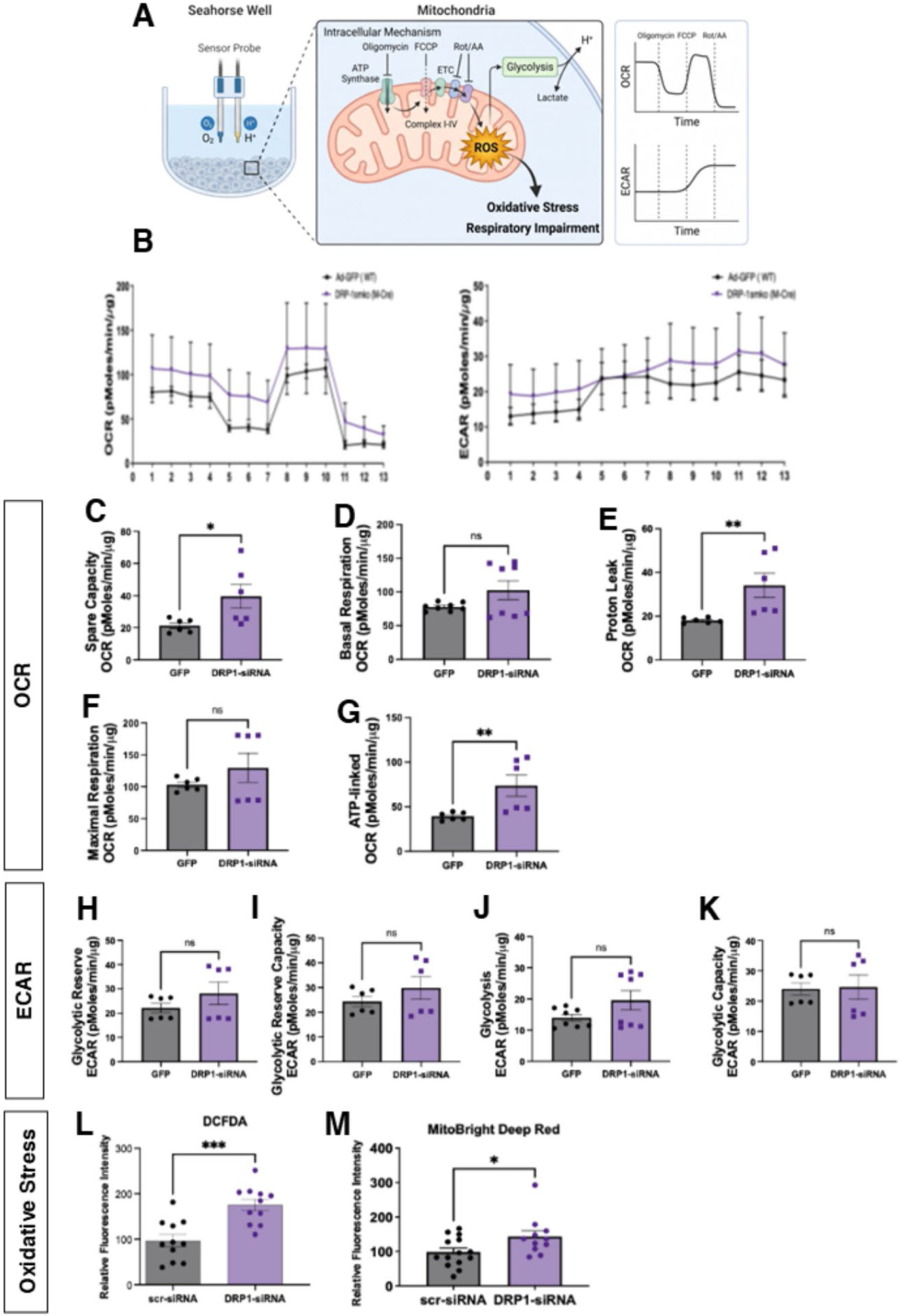
DRP1 depletion shifts mitochondrial respiration and raises oxidant load without changing glycolysis. (**A**) Schematic of the extracellular flux assay, with sequential oligomycin, FCCP, and rotenone/antimycin A injections used to derive respiratory parameters from oxygen consumption rate (OCR) and glycolytic parameters from extracellular acidification rate (ECAR). (**B**) Representative OCR (left) and ECAR (right) traces in control and DRP1-deficient conditions. (**C-G**) Respiratory parameters in control and DRP1-silenced cells: spare respiratory capacity (C), basal respiration (D), proton leak (E), maximal respiration (F), and ATP-linked respiration (G). Spare respiratory capacity, proton leak, and ATP-linked respiration increase; basal and maximal respiration are unchanged. (**H-K**) Glycolytic parameters: glycolytic reserve (H), glycolytic reserve capacity (I), glycolysis (J), and glycolytic capacity (K), none of which differ between conditions. (**L**) DCFDA fluorescence, increased in *Dnm1l* (DRP1)-silenced cells relative to scrambled siRNA controls. (**M**) MitoBright Deep Red fluorescence, also increased. Data are mean ± SEM, with individual points shown. For (L) and (M), *n* = 3 or more biological replicates per group. The respiratory and glycolytic parameters in (C-K) were compared by Mann-Whitney test and the fluorescence measurements in (L) and (M) by unpaired Student’s *t* test. \**P* < 0.05; \*\**P* < 0.01; \*\*\**P* < 0.001; ns, not significant.

We then asked whether the altered respiratory profile was accompanied by a change in redox state. DCFDA fluorescence increased in DRP1-silenced cells, consistent with greater intracellular probe oxidation (Fig. 4L). MitoBright Deep Red fluorescence also increased (Fig. 4M). Mitochondrial content, membrane potential, and dye loading could all have influenced MitoBright Deep Red fluorescence, so this measurement alone could not establish whether mitochondrial reactive oxygen species production increased. Considered alongside the elevated levels of stress-related transcripts, the increase in probe oxidation suggests that changes in cellular redox state accompanied the structural changes observed after DRP1 depletion.

### Three-dimensional reconstruction confirms mitochondrial enlargement and ER volumetric expansion

Because two-dimensional sections provided limited information about organelle volume, spatial distribution, and network complexity, we reconstructed both organelles in three dimensions.

Wild-type cells contained many individually resolvable mitochondria of mixed shapes distributed throughout the reconstructed volume. DRP1-deficient cells contained larger, elongated mitochondria that occupied more of that volume (Fig. 5A-F). Reconstructed mitochondrial area and volume both increased after DRP1 deletion (Fig. 5G-H), indicating that enlargement extended beyond an increase in length.

**Fig 5.**
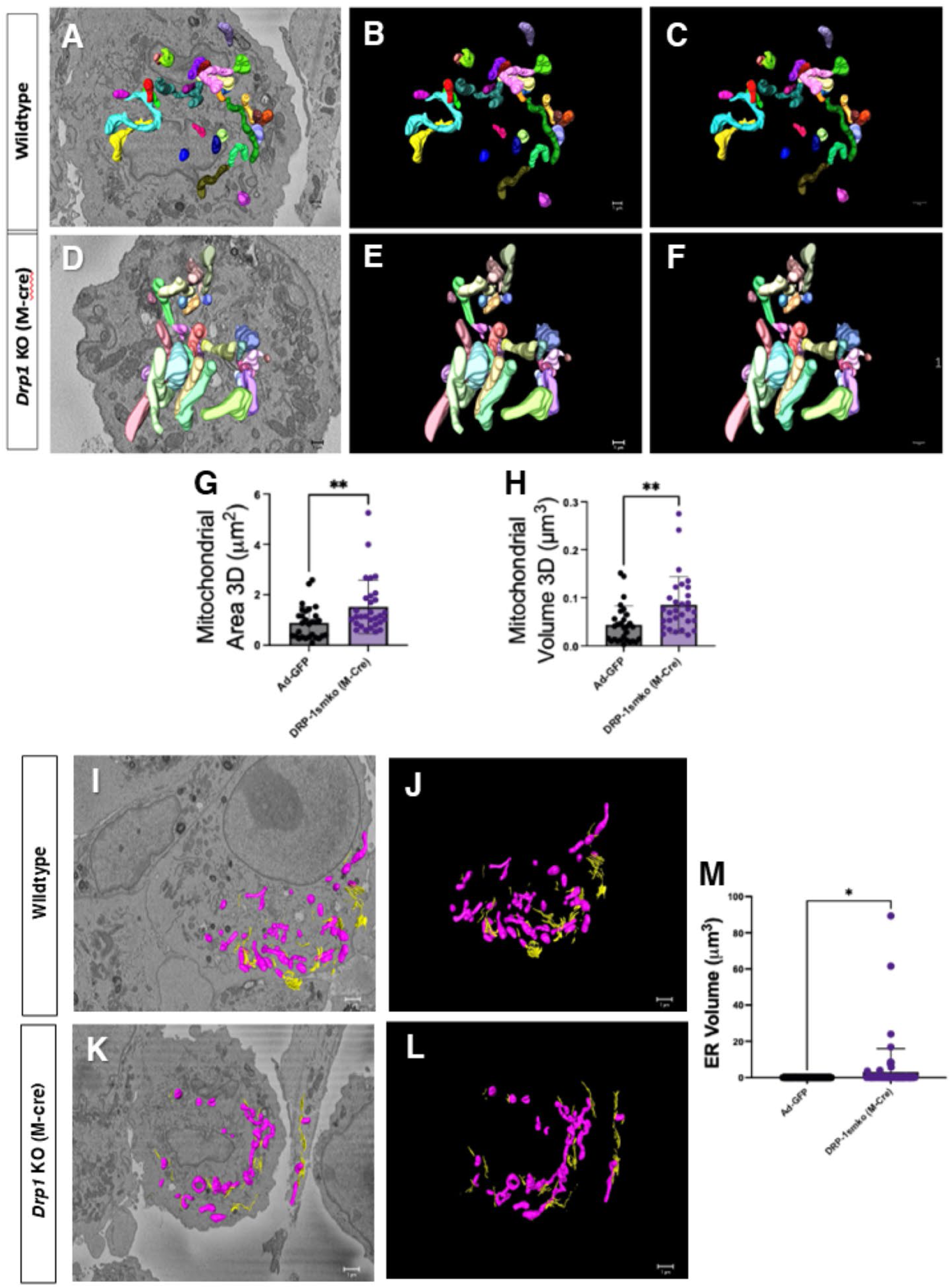
DRP1 loss enlarges mitochondria and expands ER volume in three dimensions. (**A-C**) Three-dimensional electron microscopy reconstruction of mitochondria in wild-type cells: segmented, pseudocolored mitochondria overlaid on the electron micrograph (A) and rendered alone from two orientations (B, C). (**D-F**) The same reconstruction in muscle-specific *Dnm1l* (DRP1) knockout cells, showing enlarged and elongated mitochondria. (**G, H**) Reconstructed mitochondrial area (G) and volume (H), both increased after *Dnm1l* (DRP1) deletion. (**I, J**) Three-dimensional reconstruction of the ER in wild-type cells, overlaid on the micrograph (E) and rendered alone (E′). (**K, L**) The same reconstruction in DRP1-deficient cells. (**M**) Reconstructed ER volume, increased after *Dnm1l* (DRP1) deletion. Scale bars, 1 µm. Data are mean ± SEM, compared by unpaired Student’s *t* test. For (G), (H) and (M), *n* = 3 independent biological replicates per group, with at least 10 cells or myofibers examined per replicate and 10 to 20 mitochondria evaluated per cell. Points represent individual reconstructed mitochondria in (C) and (D) and individual reconstructed ER structures in (G), not individual animals. \**P* < 0.05; \*\**P* < 0.01.

We reconstructed the ER from the same volumes. In wild-type cells, the ER formed a distributed network of membrane structures. In DRP1-deficient cells, the segmented ER was arranged differently, and total reconstructed ER volume increased (Fig. 5I-M). The two-dimensional area and three-dimensional volume measurements both indicated that the ER compartment enlarged when mitochondrial fission is blocked through DRP1 depletion. These measurements did not explain what drives the enlargement, which is a question we investigated by manipulating ATF4 directly.

### DRP1 Loss Disrupts Mitochondrial Order and Widens Contacts in *Drosophila* Muscle

We next asked whether the same relationships held in a second organism, using a *Drosophila* model in which *Drp1* was knocked down. In flight muscle, mitochondria occupy repeating positions between myofibrils, making changes in their arrangement easy to detect. Compared with controls, flies with *Drp1* knockdown had lower *Drp1* mRNA levels (Fig. 6A, M) and higher mRNA levels of *Hsc70-3* (BiP; Fig. 6B), *cryptocephal* (*crc*), which encodes the fly ATF4 ortholog (Fig. 6C, N), and *Marf*, which encodes the fly mitofusin (Fig. 6L). The increase in *Marf* mRNA was consistent with the increases in *Mfn1* and *Mfn2* mRNA levels in mouse muscle.

**Fig 6.**
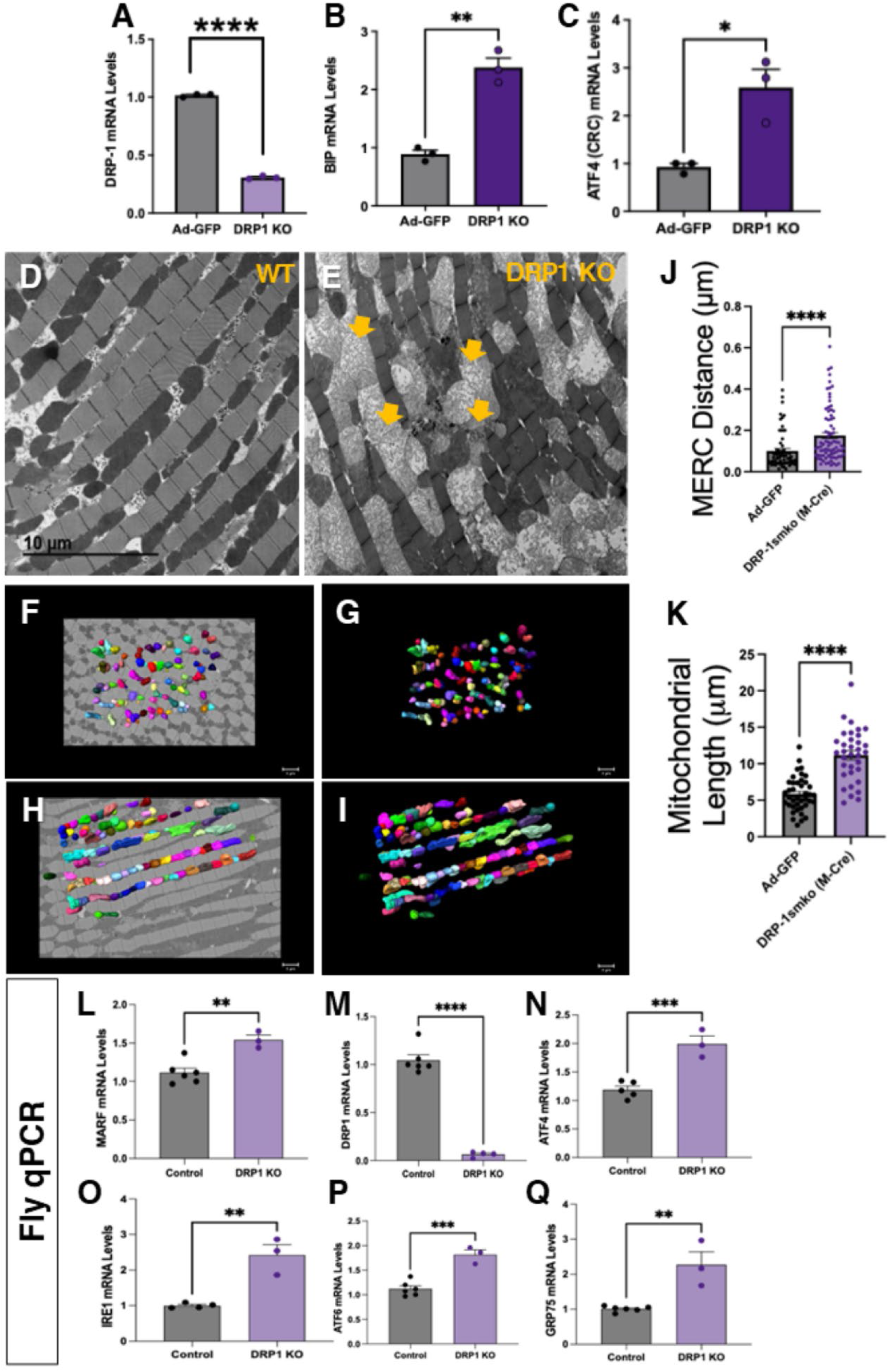
DRP1 loss disorders mitochondria and widens ER-mitochondria contacts in *Drosophila* muscle. (**A-C**) RT-qPCR of *Drp1* (A), *Hsc70-3* (BiP; B), and the fly ATF4 ortholog *cryptocephal*, labeled ATF4 (*crc*) (C), in control and *Drp1* knockout flies. (**D, E**) Electron micrographs of wild-type (D) and *Drp1* knockout (E) flight muscle; arrows mark disordered mitochondria. Scale bar, 10 µm. (**F-I**) Three-dimensional reconstructions of mitochondria in transverse (F, G) and longitudinal (H, I) orientation for wild-type (F, H) and *Drp1* knockout (G, I) muscle. (**J**) Distance between opposing ER and mitochondrial membranes at contacts, increased in *Drp1* knockout muscle. (**K**) Mitochondrial length also increased. (**L-N**) RT-qPCR of the fly mitofusin *Marf* (L), *Drp1* (M), and *crc* (ATF4; N). (**O-Q**) RT-qPCR of *Ire1* (O), *Atf6* (P), and *Hsc70-5* (GRP75; Q). Data are mean ± SEM, with individual points shown. For (J) and (K), *n* = 3 independent biological replicates per group, with at least 10 cells or myofibers examined per replicate and 10 to 20 mitochondria evaluated per cell. Each point in the RT-qPCR panels (A-C, L-Q) represents a pool of 25 flies. The comparison in (J) was made by *t*-test. Points in (J) represent individual contact sites and points in (K) individual mitochondria, not individual animals. \**P* < 0.05; \*\**P* < 0.01; \*\*\**P* < 0.001; \*\*\*\**P* < 0.0001.

Electron microscopy showed the structural consequence. Wild-type muscle contained mitochondria arranged regularly along the myofibrils. Muscle with *Drp1* knockdown contained elongated mitochondria whose positions no longer followed that arrangement. Three-dimensional reconstruction in transverse and longitudinal orientations showed the same pattern (Fig. 6D-I). Mitochondrial length increased, as did the distance between opposing membranes at ER-mitochondria contacts (Fig. 6J-K), consistent with the wider gap we measured in mouse muscle. Levels of *Ire1*, *Atf6*, and *Hsc70-5* mRNA also increased (Fig. 6O-Q). The increase in *crc* mRNA after *Drp1* knockdown paralleled the increase in *Atf4* mRNA after DRP1 loss in mouse muscle, suggesting a shared response across species and muscle types with distinct architectures.

### ATF4 gain and loss produce opposite mitochondrial phenotypes

Because *Atf4* mRNA increased after DRP1 loss in mouse muscle and *crc* mRNA increased after *Drp1* knockdown in fly muscle, we manipulated *crc* expression to test whether ATF4 contributed to changes in organelle architecture. We reconstructed mitochondria in three dimensions in *Drosophila* muscle, comparing *crc* overexpression and knockdown with the *Mef2*-GAL4 control in the *w*^1118^ background (Fig. 7A-C).

**Fig 7.**
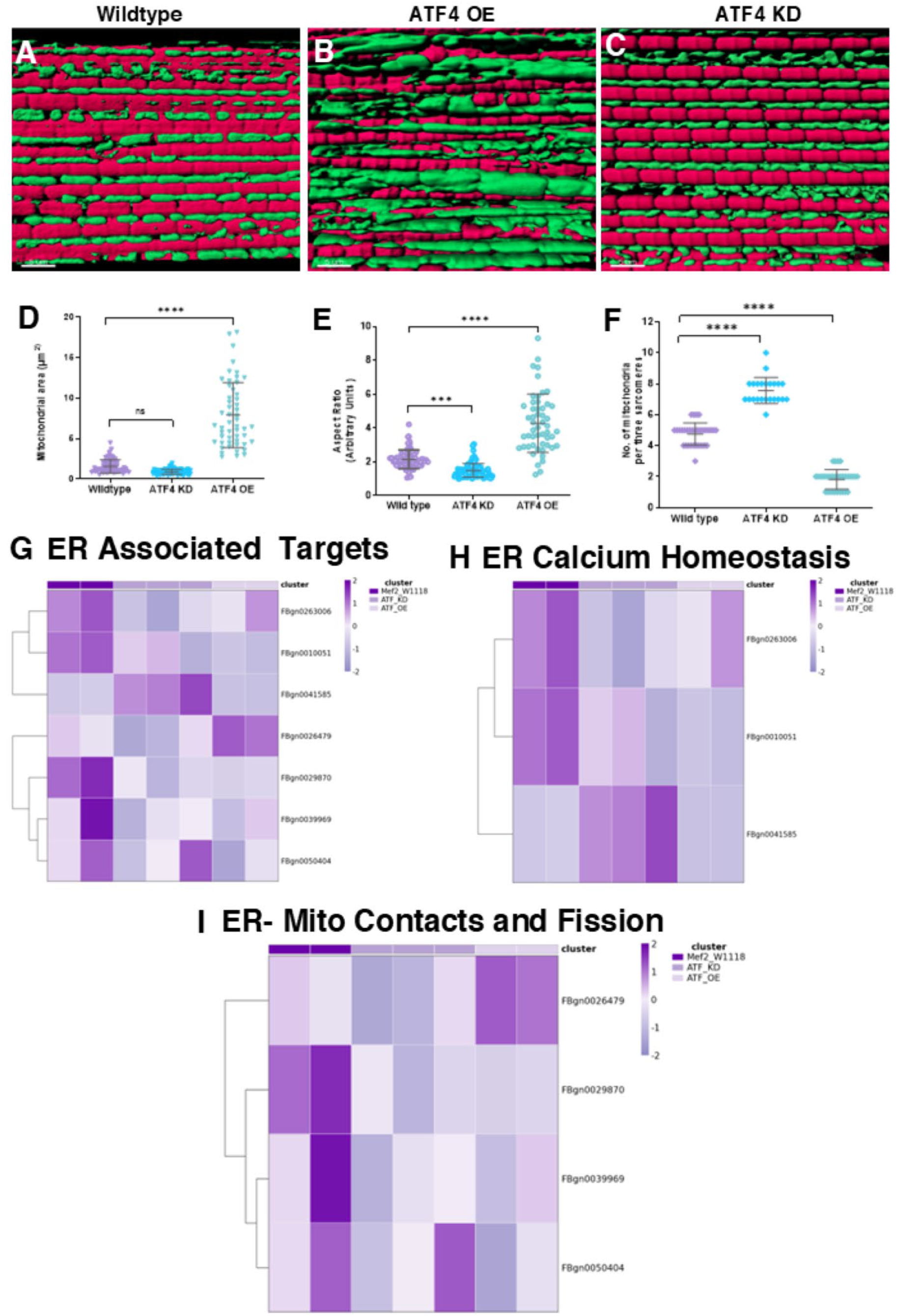
ATF4 gain and loss remodel mitochondrial architecture in opposite directions. (**A-C**) Three-dimensional reconstructions of mitochondria in control (A), ATF4-overexpressing (B), and *Atf4* knockdown (C) Drosophila muscle. Mitochondria are shown in green against sarcomeric architecture in magenta. Scale bars, 5 µm. (**D**) Mitochondrial area. ATF4 overexpression increases area relative to control, while knockdown leaves it unchanged. (**E**) Mitochondrial aspect ratio, an index of elongation. Knockdown lowers the ratio and overexpression raises it. (**F**) Mitochondrial number per three sarcomeres. Knockdown increases the number, and overexpression decreases it. (**G-I**) Hierarchically clustered heatmaps of transcriptional signatures in control (*Mef2*_*w*^1118^), *Atf4* knockdown, and ATF4 overexpression muscle, grouped as ER-associated targets (G), ER calcium homeostasis (H), and ER-mitochondria contacts and fission (I). Data in (D-F) are mean ± SEM, compared by one-way analysis of variance with Tukey’s multiple comparisons test. For (D) to (F), *n* = 3 independent biological replicates per group, with at least 10 cells or myofibers examined per replicate and 10 to 20 mitochondria evaluated per cell. Points represent individual mitochondria, not individual animals. \*\*\**P* < 0.001; \*\*\*\**P* < 0.0001; ns, not significant.

ATF4 overexpression increased mitochondrial area, and knockdown left it unchanged. Aspect ratio, an index of elongation, increased with overexpression and decreased with knockdown. Mitochondrial number per three sarcomeres increased with knockdown and decreased with overexpression (Fig. 7D-F). The combination of fewer, larger, and more elongated mitochondria after overexpression paralleled the phenotype observed after DRP1 loss.

We then asked whether these structural changes were accompanied by changes in ER-related gene expression. Hierarchical clustering of transcript levels for three gene sets, covering ER-associated targets, ER calcium homeostasis, and ER-mitochondria contacts and fission, separated the three conditions (Fig. 7G-I). Whether these transcript changes were accompanied by changes in calcium flux, contact function, or protein abundance remained to be tested directly.

### ATF4 overexpression lengthens and expands the three-dimensional ER network

We next reconstructed the ER across wild-type, ATF4 knockdown, and ATF4-overexpressing muscle, viewing each volume from five orientations (Fig. 8A-O). Wild-type ER appeared as discrete tubular profiles of mixed length distributed throughout the reconstructed region, providing a reference for the two perturbations.

**Fig 8.**
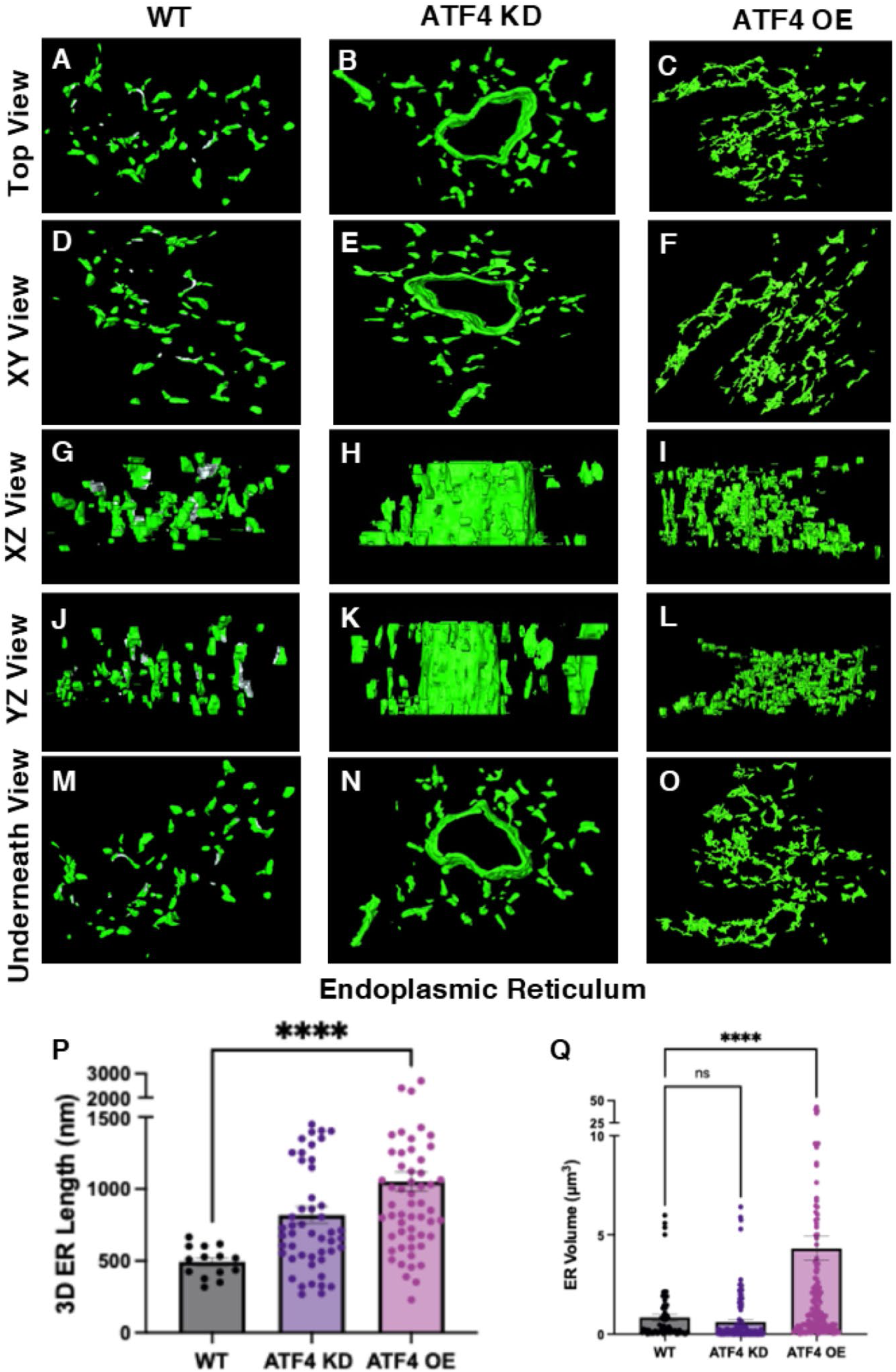
ATF4 overexpression lengthens and expands the three-dimensional ER network. (**A-O**) Three-dimensional reconstructions of the ER in wild-type, *Atf4* knockdown, and ATF4-overexpressing *Drosophila* indirect flight muscle, with segmented ER shown in green. Each condition is displayed from five orientations: top view (A-C), XY (D-F), XZ (G-I), YZ (J-L), and underneath (M-O), with wild type in the first column (A, D, G, J, M), ATF4 knockdown in the second (B, E, H, K, N), and ATF4 overexpression in the third (C, F, I, L, O). Wild-type ER appears as discrete tubular and interconnected profiles. *Atf4* knockdown ER contains a prominent ring-like structure. ATF4-overexpressing ER forms an extensive network of elongated, distributed profiles. (**P**) Total reconstructed ER length. ATF4 overexpression increases length relative to wild type. (**Q**) Reconstructed ER volume. ATF4 overexpression increases volume relative to wild type, whereas *Atf4* knockdown does not differ from wild type. Data in (P) and (Q) are mean ± SEM, compared by one-way analysis of variance with Tukey’s multiple comparisons test. For (P) and (Q), *n* = 3 independent biological replicates per group, with at least 10 cells or myofibers examined per replicate and 10 to 20 mitochondria evaluated per cell. Points represent individual reconstructed ER structures, not individual animals. \*\*\*\**P* < 0.0001; ns, not significant.

ATF4 overexpression produced the most extensive network. Elongated, spatially distributed ER structures occupied a larger share of the reconstructed volume, and this held across all viewing orientations (Fig. 8C, F, I, L, O). Reconstructed ER length increased relative to wild type, with a broad distribution that included structures far longer than any measured in control samples; ER volume also increased (Fig. 8P-Q).

After ATF4 knockdown, ER volume did not differ from wild type, and the representative reconstruction contained a prominent ring-like arrangement absent from the other reconstructions (Fig. 8B, E, H, K, N, P-Q). Thus, overexpression expanded the ER network, whereas knockdown altered its arrangement with no detectable change in ER volume.

### ATF4 overexpression shortens ER-mitochondria contacts while expanding the ER

We next asked whether ER expansion was accompanied by longer contacts with mitochondria. To address this question, we reconstructed both organelles from the same volumes and measured contact length in three dimensions (Fig. 9A-J). Wild-type volumes contained mitochondria of varied shapes with ER distributed along and between them. ATF4 knockdown volumes contained more numerous and more compact mitochondria, consistent with the aspect ratio and number measurements, with ER still distributed throughout the region. ATF4 overexpression volumes contained elongated mitochondria with ER arranged differently along their surfaces (Fig. 9A-I).

**Fig. 9.**
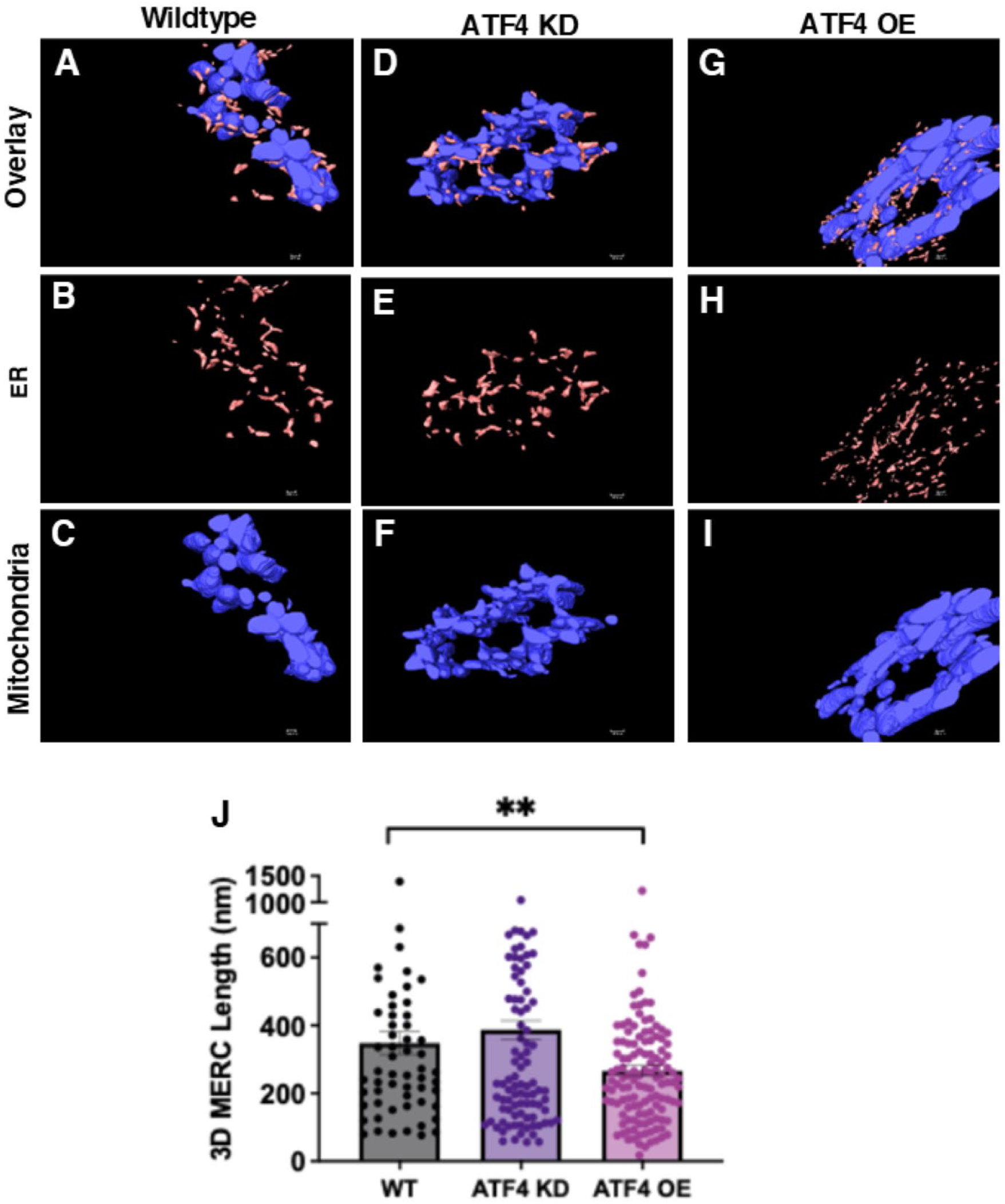
ATF4 overexpression shortens three-dimensional ER-mitochondria contacts. (**A-I**) Three-dimensional electron microscopy reconstructions of ER and mitochondria in wild-type (A-C), ATF4 knockdown (D-F), and ATF4-overexpressing (G-I) *Drosophila* indirect flight muscle. Mitochondria are pseudocolored blue and ER salmon. (A, D, G) Overlays of both compartments. (B, E, H) ER alone. (C, F, I) Mitochondria alone. ATF4 knockdown gives more numerous, compact mitochondria; ATF4 overexpression gives elongated mitochondria with ER distributed differently along their surfaces. (**J**) Three-dimensional ER-mitochondria contact length. ATF4 overexpression shortens contacts relative to wild type, while *Atf4* knockdown gives a numerically higher mean that does not differ significantly from wild type. Scale bars are shown in the reconstructions. Data in (D) are mean ± SEM, compared by one-way analysis of variance with Tukey’s multiple comparisons test. For (J), *n* = 3 independent biological replicates per group, with at least 10 cells or myofibers examined per replicate and 10 to 20 mitochondria evaluated per cell. Points represent individual contact sites, not individual animals. \*\**P* < 0.01.

Three-dimensional ER-mitochondria contact length decreased with ATF4 overexpression relative to wild type. After knockdown, mean contact length was numerically higher but did not differ significantly from wild type (Fig. 9J). ER volume and contact length therefore changed in opposite directions after ATF4 overexpression.

### Contractile stimulation raises DRP1, and ATF4 signal overlaps fission loci

Having manipulated fission and ATF4 genetically, we asked whether fission-associated transcription responds to a physiological stimulus. We applied electrical pulse stimulation to mouse C2C12 myotubes to model contractile activity. DRP1 expression rose after 4.5 hours of stimulation, glucose in the medium fell, and lactate rose over the same interval. Stimulation for 24 hours produced the same pattern (Fig. 10A-F). At both time points, DRP1 expression rose alongside changes in extracellular glucose and lactate consistent with increased glucose use.

**Fig 10.**
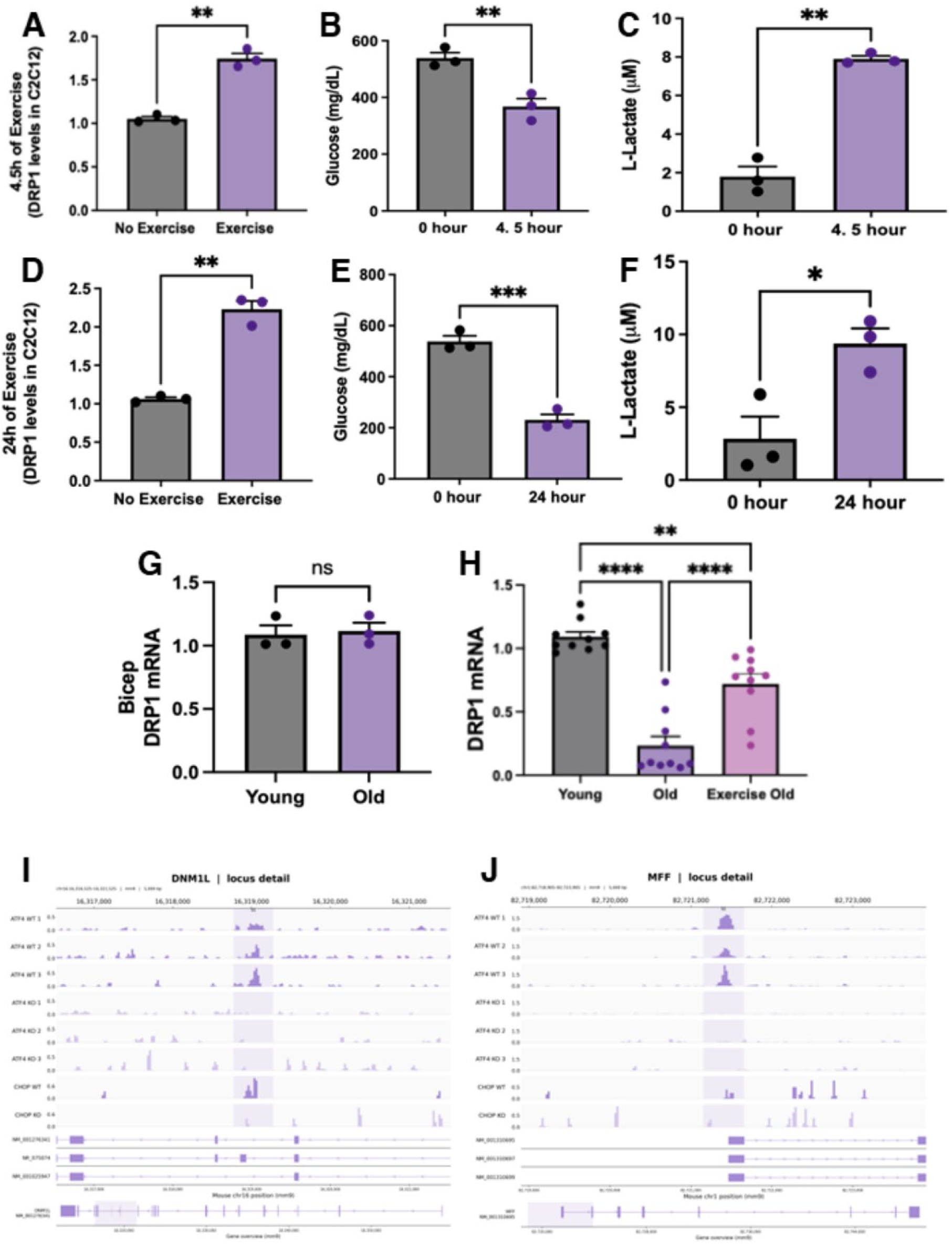
Contractile stimulation increases DRP1, and ATF4-associated signal localizes to fission sites. (**A-C**) Mouse C2C12 myotubes after 4.5 h of electrical pulse stimulation: DRP1 expression (A), extracellular glucose (B), and extracellular L-lactate (C). Stimulation raises DRP1 and lactate and lowers glucose. (**D-F**) The same measurements after 24 h of stimulation, with the same pattern. (**G**) *DNM1L* (DRP1) transcript in young and old human biceps muscle, which do not differ. (**H**) *DNM1L* (DRP1) transcript in young, old, and exercised old human muscle. DRP1 is lower in old than in young muscle and higher in exercised old than in sedentary old muscle but remains below young muscle. (**I, J**) ATF4- and CHOP-associated genomic signal at the *Dnm1l* (I) and *Mff* (J) loci. Tracks show ATF4 wild-type and knockout replicates and CHOP wild-type and knockout conditions, with gene models below and candidate intervals highlighted. Tracks are from GSE35681 (*42*) and *n* = 3 biological replicates per genotype for ATF4 wild type and *Atf4* knockout, and one replicate per condition for CHOP wild type and *Ddit3* (CHOP) knockout. Tracks are shown descriptively. Data are mean ± SEM, with individual points shown. The comparisons in (A-G) used an unpaired Student’s *t* test. The three groups in (H), which comprised separate individuals, were compared by one-way analysis of variance with Tukey’s multiple comparisons test. *n* = 3 independent experiments per group in (A-F), *n* = 3 participants per group in (G), and *n* = 10 participants per group in (H). Each point in (G) and (H) represents one participant. \**P* < 0.05; \*\**P* < 0.01; \*\*\**P* < 0.001; \*\*\*\**P* < 0.0001; ns, not significant

We then examined *DNM1L* transcript abundance in human muscle. In biceps samples, *DNM1L* transcript abundance did not differ between young and older groups. In a separate comparison, *DNM1L* transcript abundance was lower in sedentary older muscle than in young muscle. The exercised older group had higher *DNM1L* transcript abundance than the sedentary older group, with values still below those of the young group (Fig. 10G-H). In the three-group comparison, exercise status was associated with higher *DNM1L* mRNA abundance among older adults.

To ask whether ATF4 might regulate components of the fission machinery, we examined ATF4- and CHOP-associated ChIP-seq signal in ER-stressed mouse embryonic fibroblasts. We focused on *Dnm1l*, which encodes DRP1, and *Mff*, which encodes a receptor that recruits DRP1 to the mitochondrial outer membrane. Signal at both loci was greater in the wild-type ATF4 tracks than in the corresponding knockout tracks (Fig. 10I-J). Both highlighted intervals overlapped wild-type ATF4 peaks in the ChIP-Atlas reanalysis of GSE35681, identifying candidate sites for testing whether ATF4 influences *Dnm1l* and *Mff* transcription.

### ATF4-associated signal marks genes that shape ER membranes

Because changing ATF4 abundance altered ER architecture, we examined loci encoding proteins that generate and stabilize curved ER tubules. *Rtn1*, *Rtn3*, and *Rtn4*, which encode reticulons, each showed enrichment across the three wild-type ATF4 tracks, with weaker signal in the corresponding knockout tracks. *Reep5*, which encodes receptor expression-enhancing protein 5, and *Rrbp1*, which encodes the ribosome-binding protein p180, showed a similar pattern. CHOP-associated signal lay within the highlighted interval at *Rtn1* (Fig. 11A-E). Reticulons and REEP5 stabilize high-curvature ER tubules, and p180 tethers ribosomes to ER membranes and influences ER shape. These loci were candidates for investigating how ATF4 may contribute to ER lengthening and expansion.

**Fig 11.**
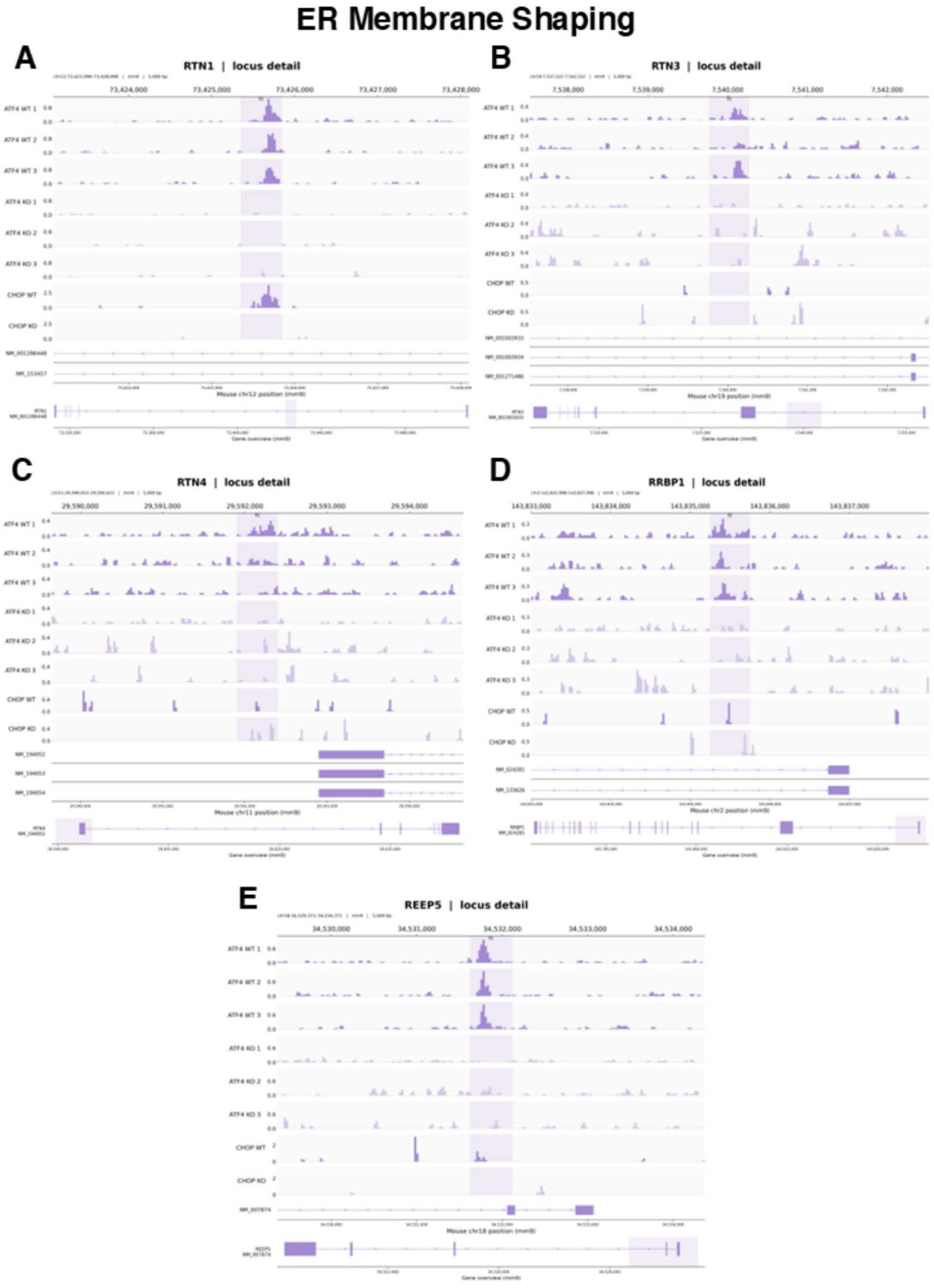
ATF4-associated signal marks genes that shape ER membranes. (**A-E**) Genomic locus views at genes controlling ER membrane curvature and tubule organization. Each panel shows three ATF4 wild-type replicates, three *Atf4* knockout replicates, and CHOP wild-type and knockout tracks, with gene models below and the candidate interval highlighted. (A) *Rtn1*, encoding reticulon 1, with enrichment across ATF4 wild-type replicates, reduced signal in knockout tracks, and CHOP signal in the same interval. (B) *Rtn3*, encoding reticulon 3. (C) *Rtn4*, encoding reticulon 4. (D) *Rrbp1*, encoding ribosome-binding protein 1 (p180), which tethers ribosomes to the ER membrane. (E) *Reep5*, encoding receptor expression-enhancing protein 5. Within the shaded intervals, ATF4 ChIP-seq signal was generally higher in the wild-type tracks than in the knockout tracks. Shading indicates candidate regulatory regions selected by visual inspection of the displayed signal. Tracks are from GSE35681 (*42*) and *n* = 3 biological replicates per genotype for ATF4 wild type and *Atf4* knockout, and one replicate per condition for CHOP wild type and *Ddit3* (CHOP) knockout. Tracks are shown descriptively.

### ATF4-associated signal also marks the ER fusion machinery

ER network organization depends on tubule fusion and junction stabilization. We therefore examined *Atl1*, *Atl2*, and *Atl3*, which encode dynamin-like GTPases that catalyze homotypic ER fusion. Each locus showed enrichment across wild-type ATF4 tracks, with reduced signal in the knockout tracks. CHOP-associated signal appeared in the same region at *Atl3*. *Lnpk*, which encodes lunapark, a protein that stabilizes three-way ER junctions, showed a similar ATF4 signal pattern (Fig. 12A-D). Together with the membrane-shaping loci, these regions pointed to candidates involved in both ER curvature and network connectivity.

**Fig 12.**
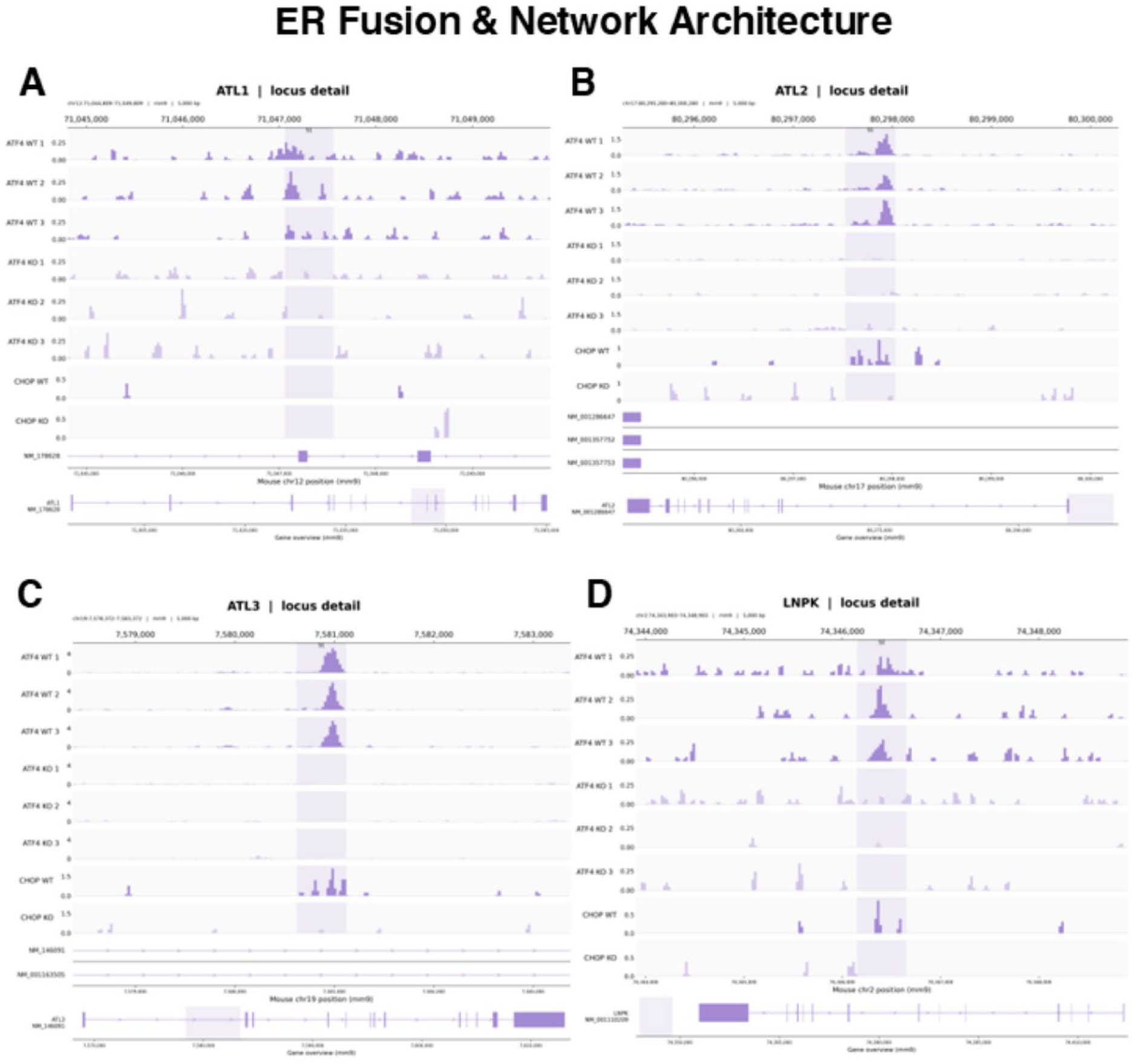
ATF4-associated signal marks the ER fusion and junction machinery. (**A-D**) Genomic locus views at genes controlling ER membrane fusion and network connectivity, with the same track layout as Fig. 11. (A) *Atl1*, encoding atlastin 1, a dynamin-like GTPase that catalyzes homotypic ER fusion. (B) *Atl2*, encoding atlastin 2, with CHOP signal near the highlighted interval. (C) *Atl3*, encoding atlastin 3, with CHOP enrichment in the same region. (D) *Lnpk*, encoding lunapark, which stabilizes three-way ER junctions, also with CHOP signal in the candidate interval. Each locus shows enrichment across ATF4 wild-type replicates and reduced signal in *Atf4* knockout tracks. As in Fig. 11, shaded intervals indicate candidate regions selected by visual inspection of the displayed ChIP-seq signal. Tracks are from GSE35681 (*42*) and *n* = 3 biological replicates per genotype for ATF4 wild type and *Atf4* knockout, and one replicate per condition for CHOP wild type and *Ddit3* (CHOP) knockout. Tracks are shown descriptively.

### CRISPR disruption of DRP1 reproduces ATF4 induction and contact-site widening

We used CRISPR-mediated DRP1 disruption as an independent test of the association between DRP1 loss, ATF4, and organelle architecture. Immunoblotting showed lower DRP1 protein abundance. *Dnm1l* transcript abundance also decreased, and *Atf4* transcript abundance increased (fig. S1A-C).

Electron microscopy revealed a similar structural phenotype. Control cells contained mitochondria of varied lengths, whereas cells with CRISPR-mediated DRP1 disruption contained elongated mitochondria. Cristae score decreased, and the distance between ER and mitochondrial membranes at contacts increased (fig. S1D-H). Thus, CRISPR-mediated DRP1 disruption also increased *Atf4* mRNA, elongated mitochondria, altered cristae organization, and widened the gap between the ER and mitochondria.

### ATF4-associated signal spans the integrated stress and unfolded protein responses

We next asked whether the same genomic signal extended to genes in the integrated stress response (ISR) and unfolded protein response (UPR). *Asns*, an established ATF4 target encoding asparagine synthetase, showed prominent signal across wild-type ATF4 tracks that was reduced in the knockouts. The same pattern was observed at *Ddit3* (encoding CHOP), *Ppp1r15a* (encoding GADD34), and *Trib3* (fig. S2A-B, D, G-H). These established targets provided a reference for interpreting the candidate regions identified elsewhere in the dataset.

Signal was also present at *Atf6*, at *Eif2ak3* and *Ern1*, which encode the ER stress sensors PERK and IRE1α, and at *Xbp1* (fig. S2C, E-F, I). The ATF4 locus itself showed a more heterogeneous distribution than the discrete peaks seen at other genes, consistent with its layered regulation.

### ATF4-associated signal covers ER calcium release, entry, and buffering

Because ER calcium handling links ER architecture to mitochondrial function, we examined loci encoding proteins involved in calcium release, entry, and buffering. *Itpr1* and *Itpr3*, which encode the type 1 and type 3 inositol 1,4,5-trisphosphate receptors, showed enrichment in the wild-type ATF4 tracks, with reduced signal in the knockout tracks. A similar pattern was observed at *Stim1*, which encodes an ER calcium sensor involved in store-operated calcium entry, and at *Canx* and *Calr*, which encode the calcium-binding chaperones calnexin and calreticulin (fig. S3A-F).

The pattern was less clear at *Orai1* and *Calr*. Four of the six highlighted 500-bp windows, at *Itpr1*, *Itpr3*, *Stim1*, and *Calr*, overlapped wild-type ATF4 peaks called by ChIP-Atlas from GSE35681. Some signal persisted in the knockout tracks at *Calr*. The highlighted windows at *Orai1* and *Canx* showed ATF4-associated signal but did not overlap a called peak at the threshold used. (fig. S3C, F).

### ATF4-associated signal marks contact-site tethers and fission components

Because changing ATF4 abundance altered contact length, we examined loci encoding contact-site proteins and components of the fission machinery. *Pacs2*, which encodes a regulator of ER-mitochondria coupling, and *Vapb* showed enrichment in wild-type ATF4 tracks, with reduced signal in the knockout tracks. *Rmdn3*, which encodes the VAPB-interacting protein PTPIP51, and *Mfn2*, which contributes to mitochondrial fusion and ER-mitochondria contacts, showed a similar pattern. So did *Inf2*, which encodes the formin that polymerizes actin at prospective fission sites, and *Hspa9*, which encodes GRP75, a chaperone in the calcium transfer complex (fig. S4A-E, J).

Signal at *Fis1*, *Vdac1*, *Vdac2*, and *Vdac3* was detectable but weaker and less consistent across the tracks (fig. S4F-I). Among the loci examined, those encoding proteins involved in tethering showed the clearest ATF4-associated signal.

### ATF4-associated signal spans every stage of ER-associated degradation

The ER disposes of misfolded proteins through ER-associated degradation. Given ATF4’s role in proteostasis, we examined loci involved in several steps of this pathway. *Hspa5*, which encodes BiP, and *Dnajb9*, which encodes the co-chaperone ERdj4, showed prominent enrichment in wild-type ATF4 tracks, with reduced signal in the knockout tracks. The mannosidase-like glycoprotein quality-control genes *Edem1*, *Edem2*, and *Edem3* showed a similar pattern, as did *Herpud1*, which encodes a protein involved in organizing the degradation complex at the membrane (fig. S5A-F).

Signal was also present at loci associated with ubiquitination and extraction. These included *Syvn1* and *Amfr*, which encode the E3 ligases HRD1 and gp78, *Os9*, which helps deliver misfolded glycoproteins to the degradation machinery, and *Vcp*, which encodes the p97 ATPase that extracts ubiquitinated substrates from the membrane. Signal at *Ube2j1* and *Ube2g2*, which encode E2 enzymes, was present in both wild-type and knockout tracks (fig. S5G-L). The candidate loci thus covered several steps of ER-associated degradation, from substrate recognition to extraction.

### ATF4-associated signal reaches ER export and selective ER turnover

ER architecture also depends on membrane export and turnover, so we examined loci encoding components of the COPII machinery and ER-phagy receptors. *Sar1a* encodes the GTPase that initiates COPII coat assembly, and *Sec16a* encodes the scaffold that organizes ER exit sites.

*Sec23a* encodes a core inner-coat component, and *Sec24d* encodes a protein that selects cargo. Each locus showed enrichment in wild-type ATF4 tracks, with reduced signal in the knockout tracks. *Sec62*, which encodes a protein involved in translocation and recovery from ER stress, showed the same pattern, as did *Retreg1* (FAM134B) and *Tex264*, which encode ER-phagy receptors (fig. S6A-G).

At each locus, we highlighted the 500-bp window with the largest positive difference in mean ATF4 ChIP-seq signal between wild-type and knockout tracks. Five of these windows, at *Sec16a*, *Sec23a*, *Sec24d*, *Retreg1*, and *Tex264*, overlapped ATF4 peaks called by ChIP-Atlas from the wild-type data. These genes are candidates for testing whether changes in ER export or selective turnover contribute to the ER expansion observed after ATF4 overexpression.

## DISCUSSION

Our findings show that loss of DRP1 remodels the ER/SR and its contacts with mitochondria in skeletal muscle. Previous work associated DRP1 deficiency in muscle to altered mitochondrial shape, calcium homeostasis, and atrophy (*27*). By quantifying the interface between the two organelles, we found that contacts became longer and occupied a greater fraction of both membranes, even as the gap between them widened (Fig. 2). Thus, the extent of contact and the proximity of the two membranes can change in different directions. Studies of fasting and obesity established that ER architecture and its contacts with mitochondria are responsive to metabolic state in the liver (*12*, *13*). Our findings extend this work on ER architectural plasticity to skeletal muscle subjected to disruption of mitochondrial dynamics.

Hinton et al. found that ATF4 contributes to closer ER–mitochondria apposition after depletion of the mitochondrial fusion protein OPA1 (*36*). In our study, DRP1 depletion widened the membrane gap and increased expression of *cryptocephal*, the *Drosophila* ATF4 ortholog (*40*), in flight muscle (Fig. 6). This association prompted us to test whether ATF4 can influence the architecture of the two organelles. ATF4 overexpression expanded the ER network while shortening three-dimensional contacts (Figs. 8 and 9). This combination links ATF4 to ER network organization as well as contact architecture. Together with the OPA1 findings, it suggests that the effects of ATF4 on the extent of contact and the distance between membranes depend on the experimental context.

A direct role for DRP1 in shaping ER membranes could help explain how loss of DRP1 remodels both organelles. ER tubules mark sites of mitochondrial constriction before DRP1 is recruited (*24*), and Adachi et al. showed that DRP1 directly tubulates peripheral ER membranes independently of GTP hydrolysis (*26*). Loss of this activity could compromise tubular organization and contribute to cisternal dilation and ballooning in muscle. Changes in the geometry of elongated mitochondria could also reshape the adjoining ER/SR. In lipid-stressed pancreatic β-cells, inhibiting DRP1 attenuated ER expansion and mitochondrial fragmentation (*41*). The different ER responses in β-cells and skeletal muscle suggest that the effect of altering DRP1 activity on ER architecture depends on the cell type, stressor, or mode of perturbation. Whether ballooning in muscle reflects changes in luminal calcium homeostasis, membrane curvature or lipid composition, or proteostatic demand remains unresolved.

The increase in *Atf4* mRNA after DRP1 loss raises the possibility that the integrated stress response (ISR) participates in this remodeling. ATF4 responds to mitochondrial stress (*31*), and PERK-dependent phosphorylation of eIF2α promotes ATF4 translation during ER stress (*29*, *30*). ATF4- and CHOP-associated ChIP-seq signals near *Dnm1l* and *Mff* in tunicamycin-treated mouse embryonic fibroblasts (*42*) suggest a possible route for transcriptional feedback onto the fission machinery (Fig. 10, I and J). Because these genes encode DRP1 and a factor that recruits it to the outer mitochondrial membrane (*20*), regulation at these loci could couple stress-responsive transcription to coordinated remodeling of both organelles through a shared effector (fig. S7). ATF4-associated signals near genes encoding reticulons and atlastins suggest an additional route through the proteins that shape and fuse ER tubules (Figs. 11 and 12). Changes in the extent, spacing, or distribution of ER-mitochondria contacts could affect calcium exchange, lipid transfer, and the positioning of mitochondrial division sites (*1–3*, *24*). The proposed ATF4-DRP1 feedback could therefore link ISR-dependent transcription to the spatial organization of interorganelle communication in skeletal muscle.

Comparisons across muscle models suggest that the context of DRP1 loss influences the structural response. Correia et al. found that adult-inducible DRP1 deletion increased ATF4 and its downstream effectors, with no detectable changes in mitochondrial morphology or respiratory capacity (*28*). Mitochondrial architecture changed in our myogenin-Cre model, in which DRP1 was deleted during development. Taken together, the models suggest that induction of ATF4 can accompany different structural outcomes. Differences in the timing, duration, or extent of DRP1 depletion may contribute to this variation. The respiratory changes in DRP1-silenced myotubes (Fig. 4) raise the question of whether changes in contact geometry contribute to bioenergetic responses in intact muscle.

The contractile stimulation experiments show that DRP1 expression is responsive to activity in cultured myotubes (Fig. 10, A-F). The human comparisons suggest that the association between DRP1 expression and age varies with the muscle or cohort examined (Fig. 10, G and H). These observations place regulation of DRP1 expression in a physiological context and raise the question of whether age or contractile activity modifies the architectural response to DRP1 deficiency.

Several limitations constrain the interpretation of these findings. We tested the effects of altering ATF4 abundance on organelle architecture in fly flight muscle. Experiments in mammalian muscle could determine whether ATF4 is required for ER/SR remodeling after DRP1 loss and whether PERK–eIF2α signaling mediates its induction. The fibroblast ChIP-seq data identify candidate regulatory regions near *Dnm1l* and *Mff*. ATF4 occupancy and its effects on transcription at these loci in muscle have yet to be established. The imaging measurements describe contact geometry. Direct assays of calcium and lipid transfer could determine the functional consequences of these changes. Morphometric tests treated individual organelles and contacts as independent observations. Because structures from the same biological replicate may be correlated, these tests can overstate the precision of inferences about differences between animals (*43*). The human data compare different participants and cannot establish whether exercise caused the observed differences in DRP1 expression.

The concurrent changes in cisternal shape and contact spacing after DRP1 loss raise the question of whether the two phenotypes share a mechanism. Selectively restoring DRP1-mediated ER tubulation could test whether cisternal dilation can be corrected while mitochondrial fission is impaired. If cisternal morphology recovered and the gap between the two membranes stayed wide, the two phenotypes could be experimentally separated. A complementary rescue of fission could then assess how remodeling of the mitochondrial network contributes to contact spacing. Pairing these perturbations with measurements of calcium handling and contractile function during acute stress, sustained stress, and recovery would help distinguish conditions in which ER/SR remodeling preserves muscle function from those in which it contributes to dysfunction.

## MATERIALS AND METHODS

### Mouse Models and Electron Microscopy

Muscle-specific DRP1 deletion used *Drp1^fl/fl^* mice crossed to a *myogenin-Cre* driver (*Drp1^fl/fl^*; *M-Cre*), with *Drp1^fl/fl^* littermates as controls. CRISPR-mediated DRP1 knockdown used a guide RNA (ThermoFisher Scientific, 13778075), and experiments were performed between three and seven days after disruption. All mouse procedures were approved by the Institutional Animal Care and Use Committee, and animals were housed and cared for in accordance with institutional guidelines for the care and use of laboratory animals. For transmission electron microscopy, soleus muscle and cultured cells were fixed in 2.5% glutaraldehyde in 0.1 M sodium cacodylate buffer and processed as described previously. Samples were imaged on a JEOL 1400+ microscope at 80 kV fitted with a Gatan Orius 832 camera. Mitochondrial and cristae morphology and ER-mitochondria contacts were traced manually in ImageJ.

### Cell Culture

C2C12 myoblasts (ATCC) were cultured and differentiated into myotubes. Primary satellite cells were isolated from the gastrocnemius and soleus muscles of *Drp1^fl/fl^*; *myogenin-Cre* mice and wild-type controls and differentiated under the same conditions. CRISPR-mediated DRP1 knockdown used a guide RNA (ThermoFisher Scientific, 13778075), and experiments were carried out between three and seven days after disruption (*28*).

### Drosophila Model

Flies were maintained on standard yeast-cornmeal agar medium at 25°C under a 12 h light/dark cycle. The *w*^1118^ strain served as the genetic background control for all fly lines, and the *Mef2-Gal4* driver (Bloomington Stock, 27390) was used for muscle-specific expression. For the Drp1 experiments (Fig. 6), indirect flight muscle from *Drp1*-deficient flies was compared with that from wild-type control flies. Muscle-specific knockdown was generated by crossing flies carrying *Mef2-Gal4* and temperature-sensitive *tub-Gal80*^ts with a *UAS-Drp1-RNAi* line (Bloomington Stock, 2682). Crosses were maintained at 18°C and shifted to 29°C at the larval stage to induce knockdown, following the conditional expression scheme as previously described (*36*). Progeny carrying the driver and RNAi construct were compared with wild-type control flies. For the ATF4 experiments (Fig. 7-9), *Mef2-Gal4* driver flies were crossed with lines carrying either RNAi against *cryptocephal* (*crc*), the fly ortholog of ATF4, or a *crc* overexpression construct, as previously described (*37*). Mitochondria were visualized using *UAS-mito-GFP*. Stocks came from the Bloomington Drosophila Stock Center, and gene nomenclature follows FlyBase. Indirect flight muscle was dissected from 2- to 3-day-old flies for imaging, and RNA for RT-qPCR was isolated from the flight muscles of 1- to 2-day-old flies.

Fly samples processed for transmission electron microscopy were embedded in 2% agarose, post-fixed in 1% osmium tetroxide, stained with 2% uranyl acetate, dehydrated through graded ethanol, and embedded in EMbed 812 resin. Sections of 80 nm were cut on an ultramicrotome, stained with 2% uranyl acetate and lead citrate, and imaged on a JEOL JEM-1230 transmission electron microscope at 120 kV (*37*).

### Human Participants and Ethics Approval

Human skeletal muscle samples came from a cohort separate from the one described previously (44). The Vanderbilt University Institutional Review Board approved the collection of this human skeletal muscle tissue under IRB number 260567. The remaining human samples came from Brazilian cohorts collected under Ethics Appreciation Presentation Certificate (CAEE) guidelines, with samples from young individuals collected under CAEE number 61743916.9.0000.5281 and samples from older individuals under CAEE number 10429819.6.0000.5285. Participants provided written informed consent before taking part, and pre-existing biopsies were used with patient consent.

The young cohort comprised individuals aged 18 to 50 years and the old cohort individuals older than 50 years. Older participants were required to be able to engage in physical exercise and to be free of chronic disease that would interfere with exercise. The young cohort comprised physical education students who were generally healthy and physically active. Both male and female samples were used. We excluded individuals with significant cancer, with comorbidities other than sarcopenia, who were pregnant or planning to become pregnant during the study period, with cognitive impairment or a psychiatric disorder affecting the ability to provide informed consent, with severe musculoskeletal injury affecting mobility or exercise capacity, reporting active substance abuse, reporting recent participation in intensive physical training, or reporting recent surgery.

### Serial Block-Face Scanning Electron Microscopy and Three-Dimensional Reconstruction

Tissue or cells was fixed in 2% glutaraldehyde in 0.1 M cacodylate buffer and stained with heavy metals in sequence: 3% potassium ferrocyanide with 2% osmium tetroxide for one hour at 4°C, 0.1% thiocarbohydrazide for 20 minutes, 2% osmium tetroxide for 30 minutes, and 1% uranyl acetate overnight at 4°C, with deionized water washes between steps. Samples were then treated with 0.6% lead aspartate for 30 minutes at 60°C, dehydrated through graded acetone, infiltrated with TAAB 812 hard epoxy resin, embedded in fresh resin, and polymerized at 60°C for 36 to 48 hours (*37*).

Polymerized blocks were sectioned for transmission electron microscopy to locate regions of interest, trimmed to 0.5 mm by 0.5 mm, and mounted on aluminum pins for serial block-face imaging. We collected 300 to 400 serial sections at 0.09 μm thickness. We assembled volumes of 300 to 400 orthoslices, comprising 50 to 100 sections, for reconstruction in Amira (ThermoFisher Scientific). An investigator blinded to condition and experienced in organelle identification segmented structural features manually by tracing contours through sequential slices, and the resulting volumetric structures were quantified and rendered in three dimensions. For *Drosophila* samples and cultured C2C12 myoblasts, we also used Imaris for three-dimensional reconstruction and volumetric quantification of mitochondrial networks (*39*).

### Electrical Pulse Stimulation

We simulated exercise in vitro by electrical pulse stimulation, following a published protocol (45). Differentiated myotubes were serum-starved in FBS-free DMEM, and the medium was changed immediately before stimulation. Carbon electrodes in C-dish culture systems delivered stimulation from a C-Pace 100 pulse generator (IonOptix, Milton, MA) at 1 Hz, with a pulse duration of 2 ms and an intensity of 11.5 V, for either 4.5 or 24 hours. Conditioned medium from stimulated and unstimulated cells was collected, centrifuged for five minutes at 800 rpm (17 rcf), and stored at −80°C until analysis.

### RNA Extraction and Quantitative PCR

Total RNA was isolated with the RNeasy kit (QIAGEN, Germantown, MD), reverse transcribed, and quantitative PCR was performed using SYBR Green chemistry. Transcript abundance was normalized to *Gapdh* and is reported as fold change relative to control. Primer pairs were designed with Primer-BLAST or taken from previously published sequences. The mouse primer sequences for the transcripts measured here, among them *Dnm1l*, *Atf4*, *Fgf21*, *Hspa5*, *Ddit3*, *Xbp1*, *Ern1*, *Eif2ak3*, *Opa1*, *Mfn1*, *Mfn2*, *Fis1*, and *Ppargc1a*, are those reported previously (*28*). The mouse primer sequences (OriGene Technologies, Inc., Rockville, MD) are listed in Table S1. Table S2 lists the *Drosophila* primer sequences for *Drp1*, *Hsc70-3*, *crc*, *Marf*, *Ire1*, *Atf6*, and *Hsc70-5*, along with the *RpL32* (Rp49) primer pair (*46*). Fly transcript abundance was normalized to *RpL32* (Rp49) and expressed as fold change relative to the control. Human *DNM1L* mRNA abundance was quantified by RT-qPCR using the primer pairs listed in table S3 and normalized to *GAPDH* (*44*). Each condition was run in triplicate (*47*).

### Extracellular Flux Analysis

Oxygen consumption rate and extracellular acidification rate were measured on an XF24 Extracellular Flux Analyzer (Agilent Technologies, Seahorse Bioscience) at a seeding density of 20,000 cells per well. We replaced the culture medium with XF medium and held the cells in a non-CO_2_ incubator for 60 minutes before the assay. After basal readings, we injected oligomycin (1 μg/mL) to estimate ATP-linked respiration, FCCP (1 μM) to estimate maximal respiratory capacity, and rotenone (1 μM) with antimycin A (10 μM) to estimate non-mitochondrial respiration. Spare respiratory capacity was calculated by subtracting basal from maximal oxygen consumption rate (*37*, *48*).

### Oxidative Stress Measurement

We measured reactive oxygen species in live cells with two fluorescent probes read on a microplate reader. Total cellular oxidant load was assessed with 2’,7’-dichlorodihydrofluorescein diacetate (DCFDA), which enters cells, is deacetylated by intracellular esterases, and becomes fluorescent on oxidation. Mitochondrial reactive oxygen species were assessed with MitoBright ROS Deep Red, which accumulates in mitochondria and emits in the far-red range on oxidation, so that its signal is read in a channel separate from DCFDA. Cells were washed, loaded with the probe in serum-free medium, incubated at 37°C in the dark, and washed again before reading.

For each condition we subtracted background fluorescence measured in dye-free wells and normalized the remaining signal to cell number or total protein content. Results are expressed relative to the untreated control group, and each experiment included at least three biological replicates.

### Immunoblotting

Cells were washed in cold PBS and lysed in cold buffer containing 25 mM Tris-HCl (pH 7.9), 5 mM MgCl_2_, 10% glycerol, 100 mM KCl, 1% NP-40, 0.3 mM dithiothreitol, 5 mM sodium pyrophosphate, 1 mM sodium orthovanadate, 50 mM sodium fluoride, and a protease inhibitor cocktail. Lysates were scraped from the dish, homogenized through a 25-gauge needle, and centrifuged at 14,000 rpm (5,268 x g) for 10 minutes at 4°C. Supernatants were diluted to 1x in Laemmli sample buffer, separated by SDS-PAGE, and transferred to nitrocellulose membranes (Bio-Rad). Membranes were blocked in 5% bovine serum albumin in Tris-buffered saline with Tween before incubation with primary antibodies (*37*).

Primary antibodies were used at 1:1,000 and included DRP1 (BD Biosciences, 612606) and GAPDH (Cell Signaling Technology, 2118) as a loading control. Secondary antibodies were IRDye 800CW anti-mouse (1:10,000; LI-COR, 925-32212) and Alexa Fluor anti-rabbit 680 (1:10,000; Invitrogen, A27042) (*28*). Membranes were imaged on a LI-COR Odyssey system, and band intensities were normalized to the loading control detected on the same membrane.

### Chromatin Immunoprecipitation Sequencing

ChIP sequencing was performed on *Atf4^+/+^*, *Atf4^-/-^*, *Chop^+/+^*, and *Chop^-/-^* mouse embryonic fibroblasts after a 10-hour treatment with tunicamycin (2 μg/mL) (*42*). Recovered DNA fragments were prepared for sequencing, and ATF4 and CHOP binding peaks at gene promoters were called using standard peak identification algorithms. The tracks shown in Fig. 10I and 10J and in fig. S2 through S6 are drawn from this data set. For the present study, we visualized the ATF4 and CHOP ChIP-seq data deposited in NCBI GEO under accession GSE35681. We plotted the deposited mm9 bedGraph signal at selected loci for ATF4 wild-type (GSM873426), ATF4 knockout (GSM873427), CHOP wild-type (GSM873424), and CHOP knockout (GSM873425) samples. Highlighted intervals denote candidate regions selected from the displayed signal.

## Statistical Analysis

Results are expressed as mean ± SEM. Two groups were compared by unpaired Student’s *t* test, except for the respiratory and glycolytic parameters in Fig. 4, the cristae volume density in Fig. 1K, and the contact-site distance in Fig. 6J, which were compared by Mann-Whitney test.

Comparisons among more than two groups used one-way analysis of variance with Tukey’s multiple comparisons test. This applied to the *Drosophila* experiments, which included control, ATF4 knockdown, and ATF4 overexpression muscle (Fig. 7D-F, 8P, 8Q, and 9J), and to the comparison of young, old, and exercised old human muscle in Figure 10H, in which the three groups comprised separate individuals.

Morphometric measurements from electron micrographs and from three-dimensional reconstructions were made on individual mitochondria, ER structures, and ER-mitochondria contact sites. Each point in those graphs therefore represents one structure rather than one animal, and the reported *P* values describe variation between structures. Each condition was analyzed in three independent biological replicates, with at least ten cells or myofibers examined per replicate and ten to twenty mitochondria evaluated per cell. Cells and imaging fields were selected at random to limit sampling bias, and segmentation and tracing were carried out by an investigator blinded to condition. Each point in the *Drosophila* RT-qPCR graphs represents a pool of 25 flies, with RNA isolated from the flight muscles of one- to two-day-old flies.

Analyses were performed in GraphPad Prism. Significance was set at *P* < 0.05 and is marked as \**P* < 0.05, \*\**P* < 0.01, \*\*\**P* < 0.001, and ****P < 0.0001. Comparisons that did not reach significance are marked ns.

## Supplementary Materials

Fig. S1. CRISPR disruption of DRP1 reproduces ATF4 induction and contact-site widening.

Fig. S2. ATF4-associated signal spans the integrated stress and unfolded protein responses.

Fig. S3. ATF4-associated signal covers ER calcium release, entry, and buffering.

Fig. S4. ATF4-associated signal marks contact-site tethers and fission components.

Fig. S5. ATF4-associated signal spans every stage of ER-associated degradation.

Fig. S6. ATF4-associated signal reaches ER export and selective ER turnover.

Fig. S7. A model for DRP1 and ATF4 in ER-mitochondria contact remodeling.

Table S1. Sequences of the mouse primers used for RT-qPCR.

Table S2. Drosophila RT-qPCR primer sequences.

Table S3. Human primers used for RT-qPCR.

Movie S1. Three-dimensional reconstruction of the ER and mitochondria in wild-type *Drosophila* flight muscle.

Movie S2. Three-dimensional reconstruction of the ER and mitochondria in ATF4-knockdown *Drosophila* flight muscle.

Movie S3. Three-dimensional reconstruction of the ER and mitochondria in ATF4-overexpressing *Drosophila* flight muscle.

## Author contributions

Conceptualization: CFA, JGG, AOH

Methodology: CFA, JGG, AGM, PK, EGL, BCM, ES, FS, MB, AK, AC, RM, AOH

Software: CFA, JGG, AGM, PK, EGL, BCM, ES, FS, MB, AK, AC, RM, AOH

Data curation: CFA, JGG, AGM, PK, EGL, BCM, ES, FS, MB, AK, AC, RM

Formal analysis: CFA, JGG

Investigation: CFA, JGG, AGM, PK, EGL, BCM, ES, FS, MB, AK, AC, RM

Resources: AOH

Validation: CFA, JGG

Funding acquisition: AOH

Project administration: AOH

Supervision: AOH

Visualization: CFA, JGG

Writing – original draft: CFA, JGG

Writing – review & editing: AGM, PK, EGL, KN, BCM, ES, FS, MB, AK, AC, RM, AOH

## Data and materials availability

The experimental results are presented in the main text and supplementary materials. The ATF4 and CHOP ChIP-seq data analyzed in this study were generated in tunicamycin-treated mouse embryonic fibroblasts and are available in the NCBI Gene Expression Omnibus under accession GSE35681. Additional data and study materials are available from the corresponding author upon reasonable request. Transfers of study materials are subject to applicable material transfer agreements.

## Acknowledgments

We sincerely thank Dr. Christopher S. Adams (George M. and Edna B. Endicott Professor of Medicine and Research and Chair of the Division of Endocrinology, Diabetes, Metabolism, and Nutrition, Mayo Clinic) for generously providing the ATF4 overexpression virus and its corresponding matched control virus. We also gratefully acknowledge the provision of ATF4-floxed (*Atf4*^fl/fl^) mice, which enabled the generation of complementary loss-of-function models to investigate the role of ATF4 in regulating mitochondrial and ER/SR architecture during cellular stress. We extend our sincere appreciation to Dr. E. Dale Abel (William S. Adams Distinguished Professor of Medicine and Chair of the Department of Medicine, David Geffen School of Medicine, University of California, Los Angeles) for generously providing the muscle-specific DRP1 knockout (DRP1-MCre) cells. These resources enabled us to independently investigate the contribution of DRP1 to mitochondrial and ER/SR morphological remodeling and interorganelle communication using complementary experimental datasets. We are deeply grateful for their scientific generosity and willingness to share these valuable experimental resources, which facilitated complementary gain- and loss-of-function approaches and strengthened our investigation of the ATF4-DRP1 regulatory axis during activation of the integrated stress response.

