## Supplementary Materials for "ATF4 influences endoplasmic reticulum dilation and mitochondria-ER contact distance in response to DRP1 loss in skeletal muscle"

*Corresponding author. Email: antentor.o.hinton.jr@vanderbilt.edu (AOH)
† These authors contributed equally to this work.


**This PDF file includes:**


Fig. S1. CRISPR disruption of DRP1 reproduces ATF4 induction and contact-site widening.
Fig. S2. ATF4-associated signal spans the integrated stress and unfolded protein responses.
Fig. S3. ATF4-associated signal covers ER calcium release, entry, and buffering.
Fig. S4. ATF4-associated signal marks contact-site tethers and fission components.
Fig. S5. ATF4-associated signal spans every stage of ER-associated degradation.
Fig. S6. ATF4-associated signal reaches ER export and selective ER turnover.
Fig. S7. A model for DRP1 and ATF4 in ER-mitochondria contact remodeling.
Table S1. Sequences of the mouse primers used for RT-qPCR.
Table S2. Drosophila RT-qPCR primer sequences.
Table S3. Human primers used for RT-qPCR.


**Other Supplementary Materials for this manuscript include the following:**


Movie S1. Three-dimensional reconstruction of the ER and mitochondria in wild-type *Drosophila* flight muscle.
Movie S2. Three-dimensional reconstruction of the ER and mitochondria in ATF4-knockdown *Drosophila* flight muscle.
Movie S3. Three-dimensional reconstruction of the ER and mitochondria in ATF4-overexpressing *Drosophila* flight muscle.

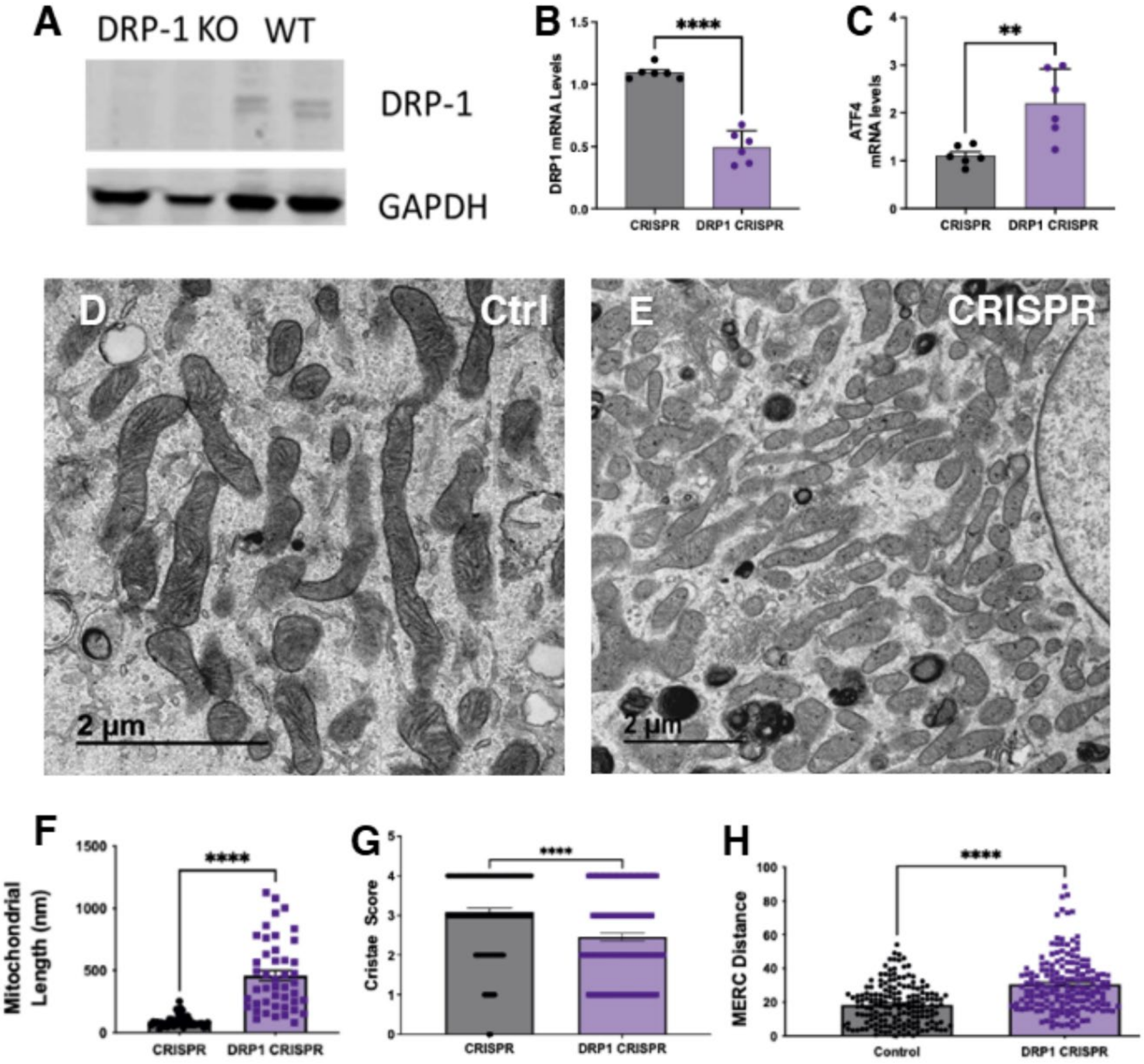



**Fig. S1. CRISPR disruption of DRP1 reproduces ATF4 induction and contact-site widening.**

(**A**) Immunoblot of DRP1 in DRP1-deficient and wild-type samples, with GAPDH as loading control. (**B**) *Dnm1l* (DRP1) mRNA, reduced after CRISPR-mediated disruption. (**C**) *Atf4* mRNA, increased in the same samples. (**D, E**) Transmission electron micrographs of control (D) and DRP1 CRISPR (E) cells. Control cells contain mitochondria of mixed length; CRISPR cells contain elongated profiles. Scale bars, 2 µm. (**F**) Mitochondrial length, increased after DRP1 disruption. (**G**) Cristae score, which differs between conditions. (**H**) Distance between mitochondrial and ER membranes at contacts, increased after DRP1 disruption. Data are mean ± SEM, compared by unpaired Student's *t* test. For (F) to (H), $n = 3$ independent biological replicates per group, with at least 10 cells or myofibers examined per replicate and 10 to 20 mitochondria evaluated per cell. Transcript abundance was normalized to *Gapdh* and is expressed as fold change relative to control, with each condition run in technical triplicate. Points in (F-H) represent individual mitochondria or individual contact sites, not individual animals. **$P < 0.01$; ****$P < 0.0001$.

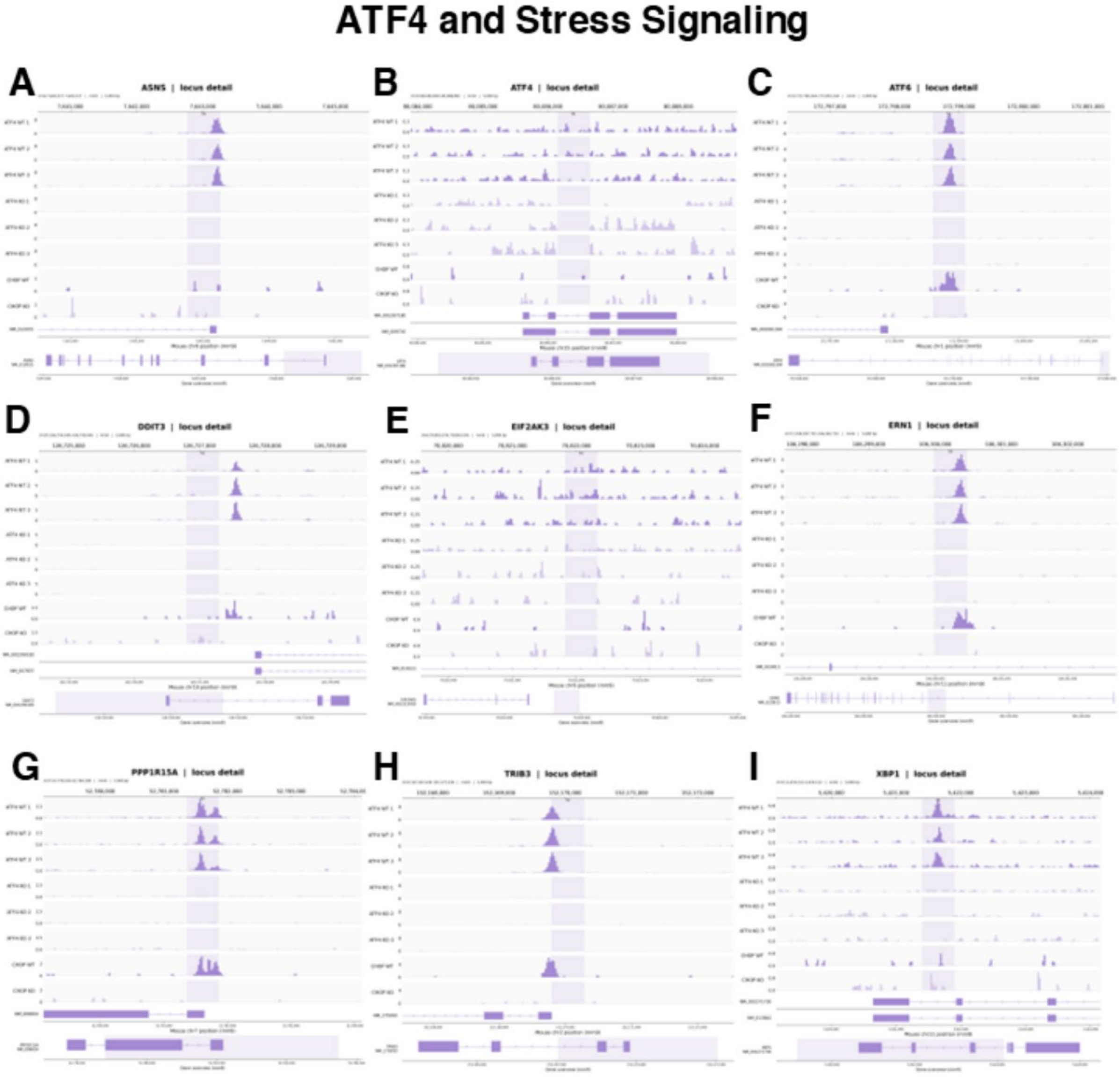


**Fig. S2. ATF4-associated signal spans the integrated stress and unfolded protein responses.**

(**A-I**) Genomic locus views at genes in cellular stress adaptation and ER homeostasis. Each panel shows three ATF4 wild-type replicates, three *Atf4* knockout replicates, and CHOP wild-type and knockout tracks, with gene models below and the candidate interval highlighted. (A) *Asns*, encoding asparagine synthetase, an established ATF4 target. (B) The *Atf4* locus itself, which carries a more heterogeneous distribution than the discrete peaks at other genes. (C) *Atf6*. (D) *Ddit3*, encoding CHOP. (E) *Eif2ak3*, encoding PERK. (F) *Ern1*, encoding IRE1 alpha. (G) *Ppp1r15a*, encoding GADD34. (H) *Trib3*. (I) *Xbp1*. Apart from the *Atf4* locus, each gene shows enrichment across wild-type replicates and reduced signal after *Atf4* deletion, with CHOP-associated signal in several of the same intervals. Recovery of the established ATF4 targets *Asns*, *Ddit3*, *Ppp1r15a*, and *Trib3* provides an internal reference for the candidate regions identified in the other figures. Shading indicates candidate regulatory regions selected by visual inspection of the displayed signal. Tracks are from GSE35681 (*40*) and $n = 3$ biological replicates per genotype for ATF4 wild type and *Atf4* knockout, and one replicate per condition for CHOP wild type and *Ddit3* (CHOP) knockout.

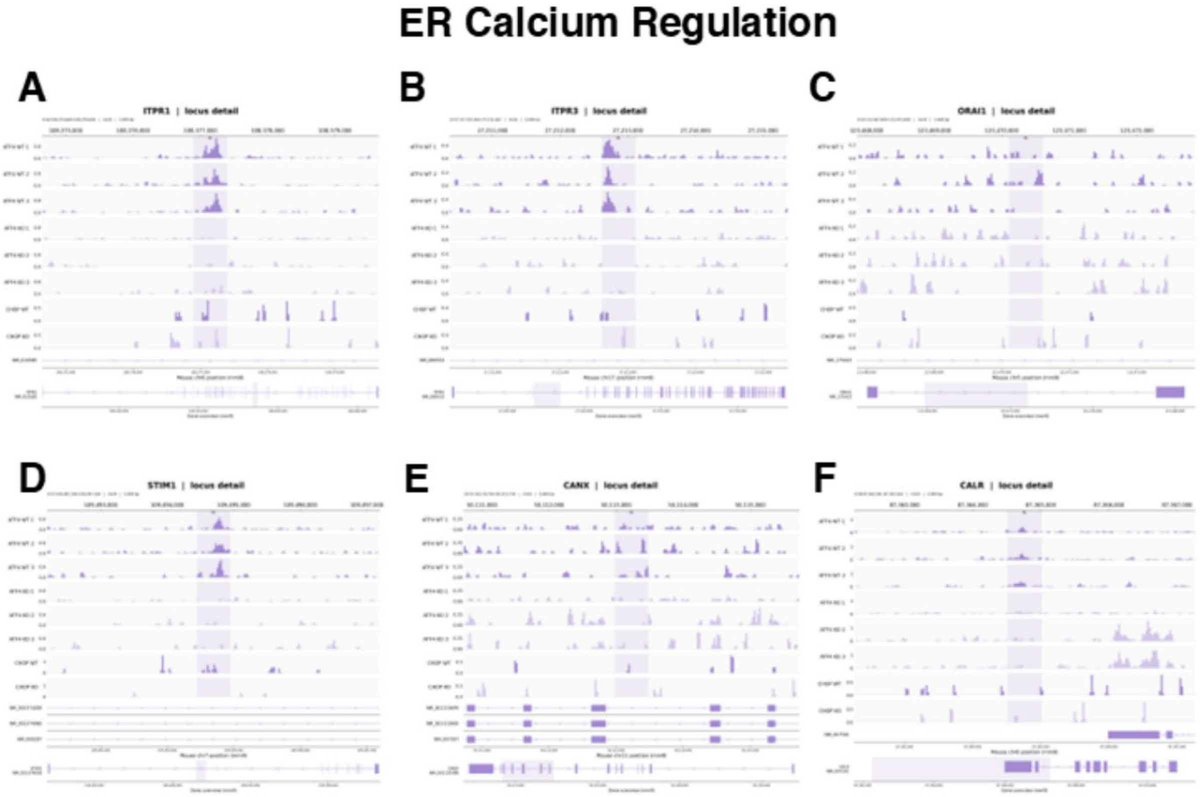


**Fig. S3. ATF4-associated signal covers ER calcium release, entry, and buffering.**
(**A-F**) Genomic locus views at genes in ER calcium handling, with the track layout of fig. S2. (A) *Itpr1* and (B) *Itpr3*, encoding the type 1 and type 3 inositol 1,4,5-trisphosphate receptors, both with enrichment across ATF4 wild-type replicates and reduced knockout signal. (C) *Orai1*, encoding the plasma membrane channel for store-operated entry, which carries signal in wild-type tracks and in the knockouts. (D) *Stim1*, encoding the luminal calcium sensor that activates ORAI channels. (E) *Canx*, encoding calnexin. (F) *Calr*, encoding calreticulin, which retains some signal in knockout tracks. The *Orai1* and *Calr* intervals require formal peak calling and replicate-level statistics before they are interpreted alongside the others. Shading indicates candidate regulatory regions selected by visual inspection of the displayed signal. Tracks are from GSE35681 (*40*) and $n = 3$ biological replicates per genotype for ATF4 wild type and *Atf4* knockout, and one replicate per condition for CHOP wild type and *Ddit3* (CHOP) knockout.

### ER-Mitochondria Contacts and Fission

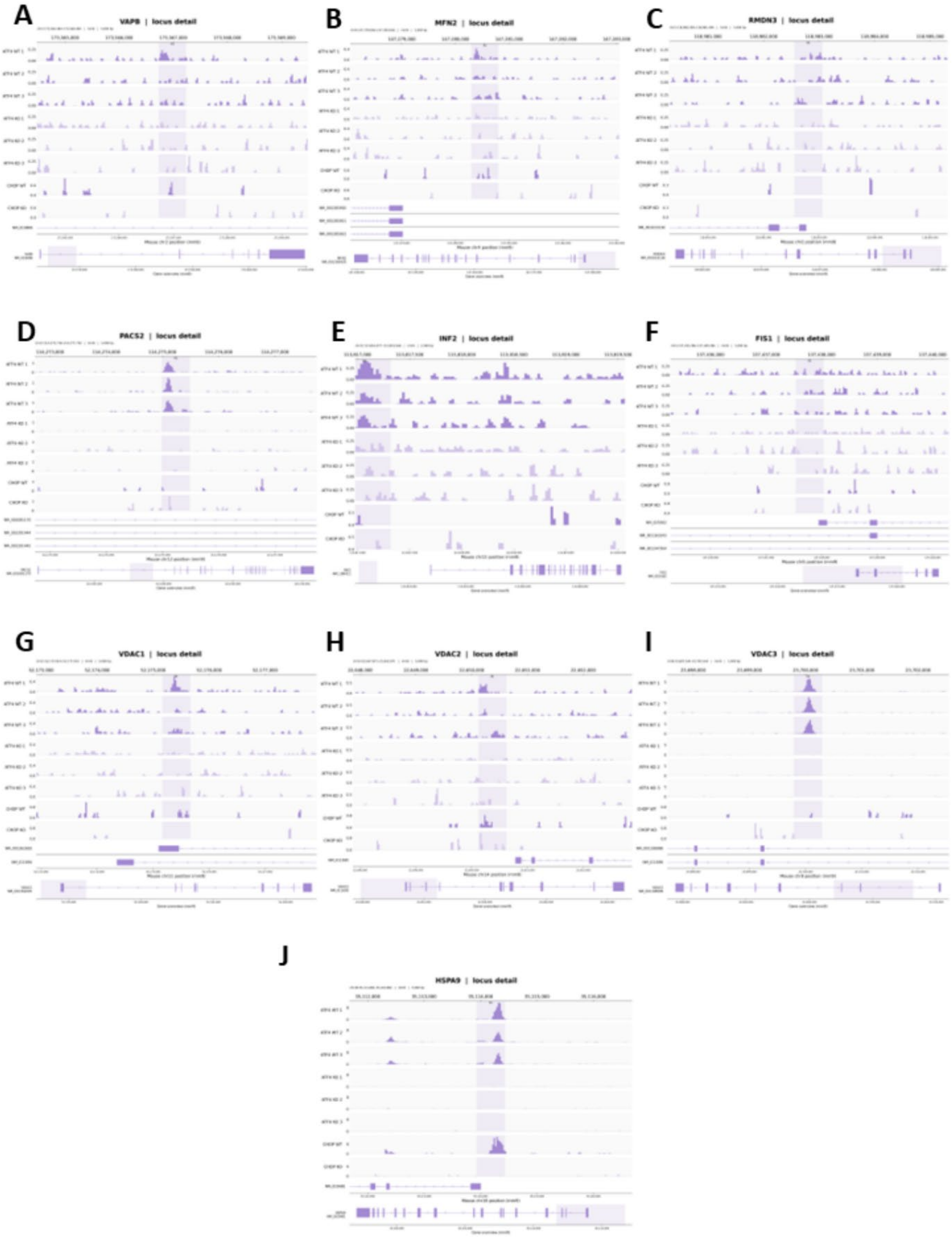

**Fig. S4. ATF4-associated signal marks contact-site tethers and fission components.**

**(A-J)** Genomic locus views at genes in ER-mitochondria tethering, fission, and outer membrane transport, with the track layout of fig. S2. (A) *Vapb*, the ER partner of PTPIP51. (B) *Mfn2*, which tethers as well as fuses. (C) *Rmnd3*, encoding PTPIP51. (D) *Pacs2*, which couples ER and mitochondrial membranes. (E) *Inf2*, encoding the formin that polymerizes actin at prospective fission sites. (F) *Fis1*. (G-I) *Vdac1* (G), *Vdac2* (H), and *Vdac3* (I), encoding the outer membrane anion channels. (J) *Hspa9*, encoding the GRP75 chaperone of the calcium transfer complex. The tethering genes *Vapb*, *Mfn2*, *Rmnd3*, *Pacs2*, *Inf2*, and *Hspa9* carry the clearest enrichment across wild-type replicates with reduced knockout signal, whereas signal at *Fis1* and the three *Vdac* loci is weaker and less consistent between replicates. Shading indicates candidate regulatory regions selected by visual inspection of the displayed signal. Tracks are from GSE35681 (*40*) and $n = 3$ biological replicates per genotype for ATF4 wild type and *Atf4* knockout, and one replicate per condition for CHOP wild type and *Ddit3* (CHOP) knockout.

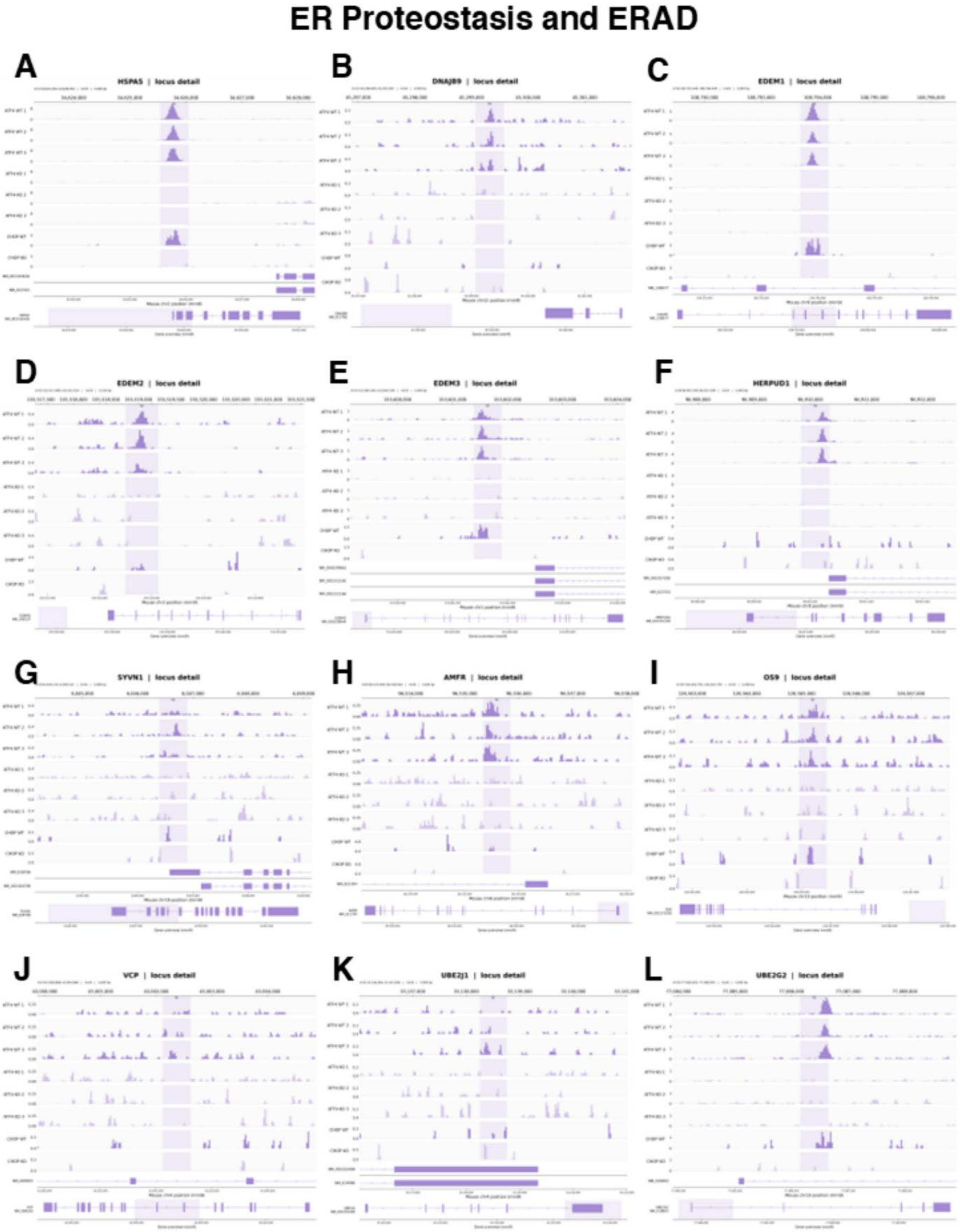


**Fig. S5. ATF4-associated signal spans every stage of ER-associated degradation.**

(**A-L**) Genomic locus views at genes in ER protein folding, quality control, and ER-associated degradation, with the track layout of fig. S2. (A) *Hspa5*, encoding BiP/GRP78. (B) Dnajb9, encoding the co-chaperone ERdj4. (C-E) *Edem1* (C), *Edem2* (D), and *Edem3* (E), encoding the mannosidase-like proteins that mark misfolded glycoproteins for degradation. (F) *Herpud1*, which organizes the degradation complex at the membrane. (G) *Syvn1*, encoding the E3 ligase HRD1. (H) *Amfr*, encoding gp78. (I) *Os9*, which delivers misfolded glycoproteins to those ligases. (J) *Vcp*, encoding the p97 ATPase that extracts ubiquitinated substrates. (K) *Ube2j1* and (L) *Ube2g2*, encoding ubiquitin-conjugating enzymes, both of which carry signal in wild-type tracks that is also present in the knockouts. The remaining loci show enrichment across wild-type replicates with reduced signal after *Atf4* deletion. Shading indicates candidate regulatory regions selected by visual inspection of the displayed signal. Tracks are from GSE35681 (*40*) and $n = 3$ biological replicates per genotype for ATF4 wild type and *Atf4* knockout, and one replicate per condition for CHOP wild type and *Ddit3* (CHOP) knockout.

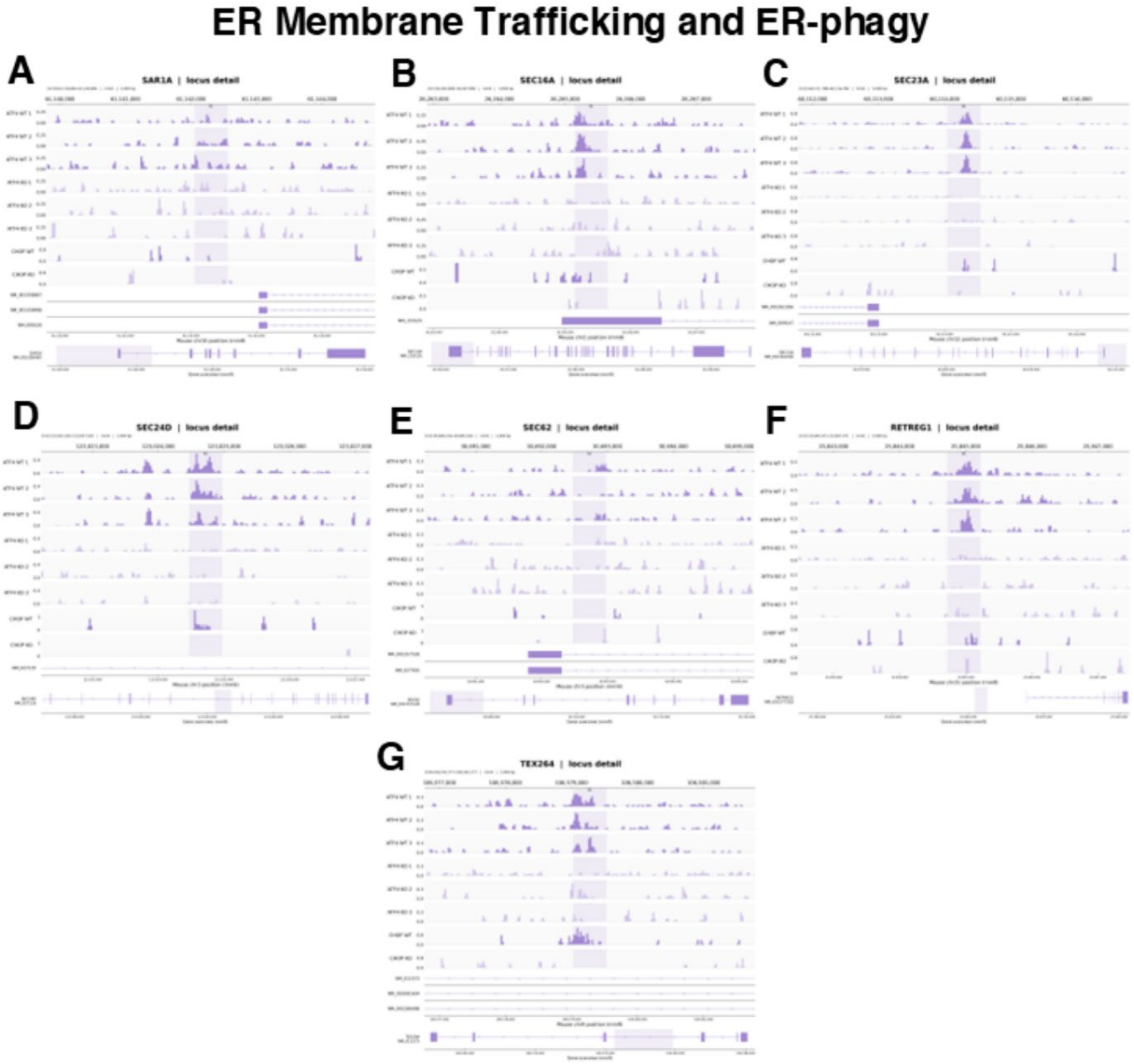


**Fig. S6. ATF4-associated signal reaches ER export and selective ER turnover.**

(**A-G**) Genomic locus views at genes in ER-to-Golgi transport, protein export, and selective ER turnover, with the track layout of fig. S2. (A) *Sar1a*, encoding the GTPase that initiates COPII coat assembly. (B) *Sec16a*, the scaffold that organizes ER exit sites. (C) *Sec23a*, a core COPII inner-coat component. (D) *Sec24d*, which selects cargo for transport carriers. (E) *Sec62*, which participates in translocation and in recovery from ER stress. (F) *Retreg1*, encoding the ER-phagy receptor FAM134B. (G) *Tex264*, encoding a second ER-phagy receptor. Each locus shows enrichment across ATF4 wild-type replicates with reduced signal in knockout tracks. Shading indicates candidate regulatory regions selected by visual inspection of the displayed signal. Tracks are from GSE35681 (*40*) and $n = 3$ biological replicates per genotype for ATF4 wild type and *Atf4* knockout, and one replicate per condition for CHOP wild type and *Ddit3* (CHOP) knockout.

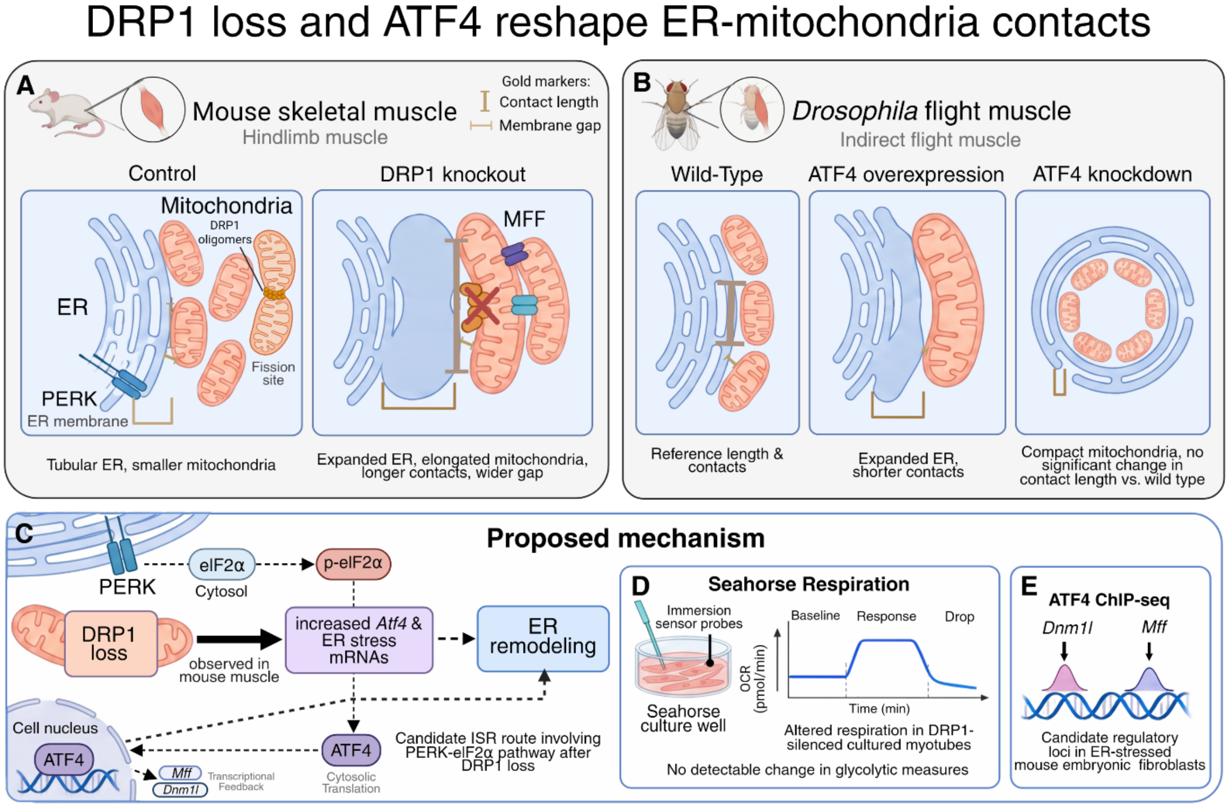


**Fig. S7. A model for DRP1 and ATF4 in ER-mitochondria contact remodeling.**

(**A**) DRP1 oligomers are shown at a mitochondrial fission site in control mouse hindlimb skeletal muscle. Muscle-specific DRP1 knockout elongated mitochondria, expanded the endoplasmic reticulum (ER), lengthened ER-mitochondria contacts, and widened the gap between opposing membranes. The crossed-out DRP1 symbol denotes loss of DRP1, and gold markers distinguish contact length from membrane separation. (**B**) In *Drosophila* indirect flight muscle, ATF4 overexpression expanded the ER and shortened three-dimensional ER-mitochondria contacts. ATF4 knockdown produced more numerous, compact mitochondria and altered ER organization, with no significant change in contact length relative to wild type. (**C**) The solid arrow denotes the observed increase in *Atf4* and other ER stress-related mRNAs after DRP1 loss in mouse muscle. Dashed arrows depict a proposed integrated stress response in which PERK-dependent phosphorylation of eIF2α promotes ATF4 translation in the cytosol. The model proposes that nuclear ATF4 contributes to ER remodeling and may provide transcriptional feedback on mitochondrial fission through *Dnm1l* and *Mff*. (**D**) Seahorse extracellular flux analysis showed altered respiration in DRP1-silenced cultured myotubes, with no detectable change in glycolytic measures. The oxygen consumption rate (OCR) trace is schematic. (**E**) ATF4-associated ChIP-seq signals at *Dnm1l* and *Mff* in ER-stressed mouse embryonic fibroblasts identify candidate regulatory loci for the proposed feedback.

**Table S1. Sequences of the mouse primers used for RT-qPCR.** Forward and reverse mouse primer sequences are given 5′ to 3′. *Gapdh* served as the reference gene for normalization.

| Mouse gene | Forward primer (5′→3′) | Reverse primer (5′→3′) |
| --- | --- | --- |
| *Dnm1l* (DRP1) | GCGAACCTTAGAATCTGTGGACC | CAGGCACAAATAAAGCAGGACGG |
| *Atf4* | AACCTCATGGGTTCTCCAGCGA | CTCCAACATCCAATCTGTCCCG |
| *Fgf21* | ATCAGGGAGGATGGAACAGTGG | AGCTCCATCTGGCTGTTGGCAA |
| *Hspa5* (BiP/GRP78) | ATGGCTGGAATGGCCTTAGC | GCACCCTTGATTGCTTCTGAT |
| *Ddit3* (CHOP) | GTCCCTAGCTTGGCTGACAGA | TGGAGAGCGAGGGCTT |
| *Xbp1* | ACACGTTTGGGAATGGACAC | CCATGGGAAGATGTTCTGGG |
| *Ern1* (IRE1α) | GGCTACCATTATCCTGAGCACC | CTCCTTCTGGAACTGTTGGTGC |
| *Eif2ak3* (PERK) | CCGATGTCAGTGACAACAGCTG | AAGACAACGCCAAAGCCACCAC |
| *Opa1* | ATACTGGGATCTGCTGTTGG | AAGTCAGGCACAATCCACTT |
| *Mfn1* | CCAGGTACAGATGTCACCACAG | TTGGAGAGCCGCTCATTCACCT |
| *Mfn2* | GCCGGACGAGCAATGGGAAG | ATGGAGGGCATGGGCCAGTT |
| *Fis1* | GCTGGTTCTGTGTCCAAGAGCA | GACATAGTCCCGCTGTTCCTCT |
| *Ppargc1a* (PGC-1α) | GAATCAAGCCACTACAGACACCG | CATCCCTCTTGAGCCTTTCGTG |
| *Gapdh* (reference gene) | AACGACCCCTTCATTGAC | TCCACGACATACTCAGCAC |

**Table S2. *Drosophila* RT-qPCR primer sequences.** Forward and reverse primer sequences are given 5′ to 3′. *RpL32* (Rp49) as the reference gene for normalization.

| Fly gene | Forward primer (5′→3′) | Reverse primer (5′→3′) |
| --- | --- | --- |
| *Drp1* | TCCACAATCTTCTCGTGCAG | CATTCACGAGGAGATGCAGC |
| *Hsc70-3* (BiP/GRP78) | CGCATCGAAATTGAATCCTT | TTCAGGGTGGAACGGAATAG |
| *crc* (ATF4) | TCGCAAAAGTTGGTTAAACG | TCCGTAGGATTCAACTGCTG |
| *Marf* | GTATGTCCATGAGACGACCA | CTTGTACACATAGCTTTCGA |
| *Ire1* | GAACGCGAGTGCGAAGAAAA | CTGATGCAATAAGCCCGCTG |
| *Atf6* | TGAGCCTAATTCGTCTCCCAC | TAGACCGCCTCTTCGTTAGAA |
| *Hsc70-5* (GRP75) | CGCGTACCCAAGTTTCTGC | CGGAACATGCTAGAAGCTCC |
| *RpL32* (Rp49) | AGGCCCAAGATCGTGAAGAA | TCGATACCCTTGGGCTTGC |

**Table S3. Human primers used for RT-qPCR primer sequences.** Forward and reverse primer sequences are shown in the 5′ to 3′ direction. *GAPDH* was used as the reference gene for normalization.

| Human gene | Forward primer (5′→3′) | Reverse primer (5′→3′) |
| --- | --- | --- |
| *DNM1L (encodes DRP1)* | GGCGCTAATTCCTGTCATAA | CAGGCTTTCTAGCACTGAGC |
| *GAPDH* (reference gene) | TGCACCACCAACTGCTTAGC | GGCATGGACTGTGGTCATGAG |

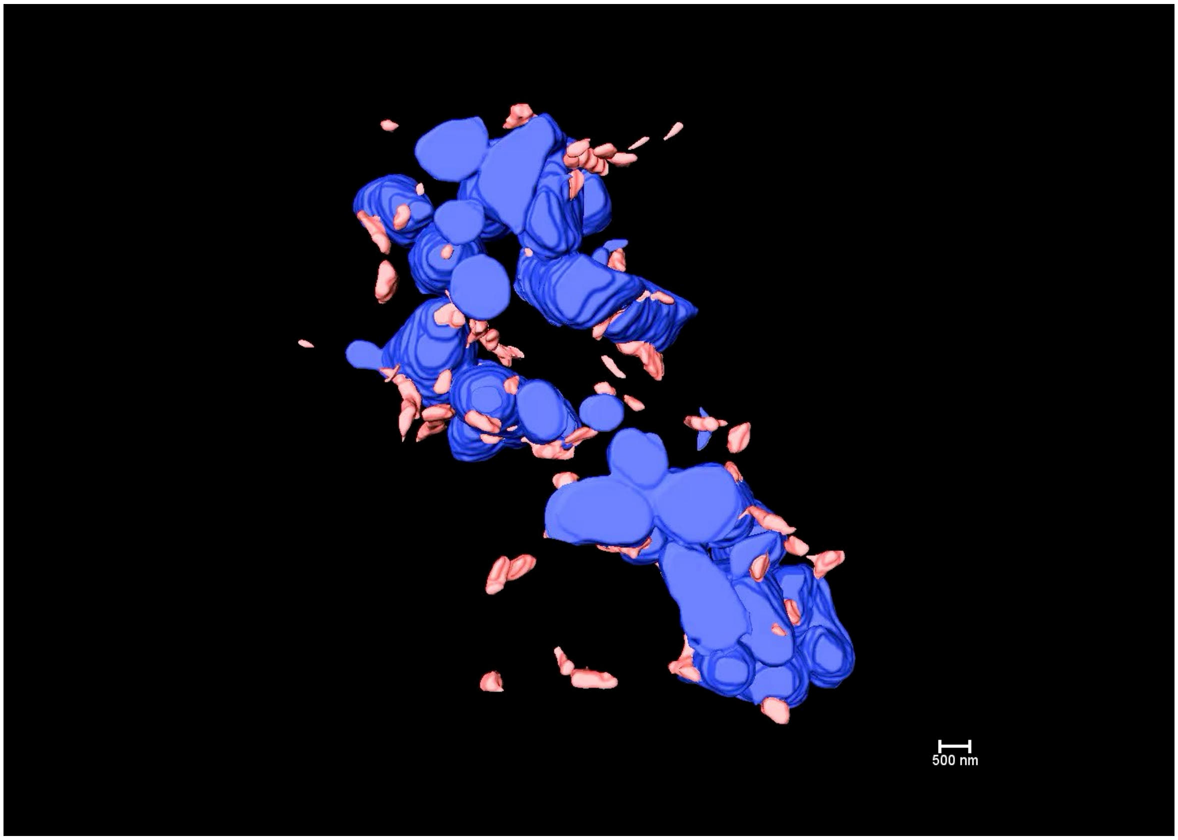


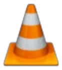

Media1 video.mp4

**Movie S1.**

Rotating three-dimensional reconstruction of ER and mitochondria in wild-type (WT) *Drosophila* indirect flight muscle, corresponding to the still views in Fig. 9A-C. Mitochondria are pseudo colored blue and ER salmon. The model rotates through a full turn so that contact sites hidden in any single projection can be followed around the mitochondrial surface.

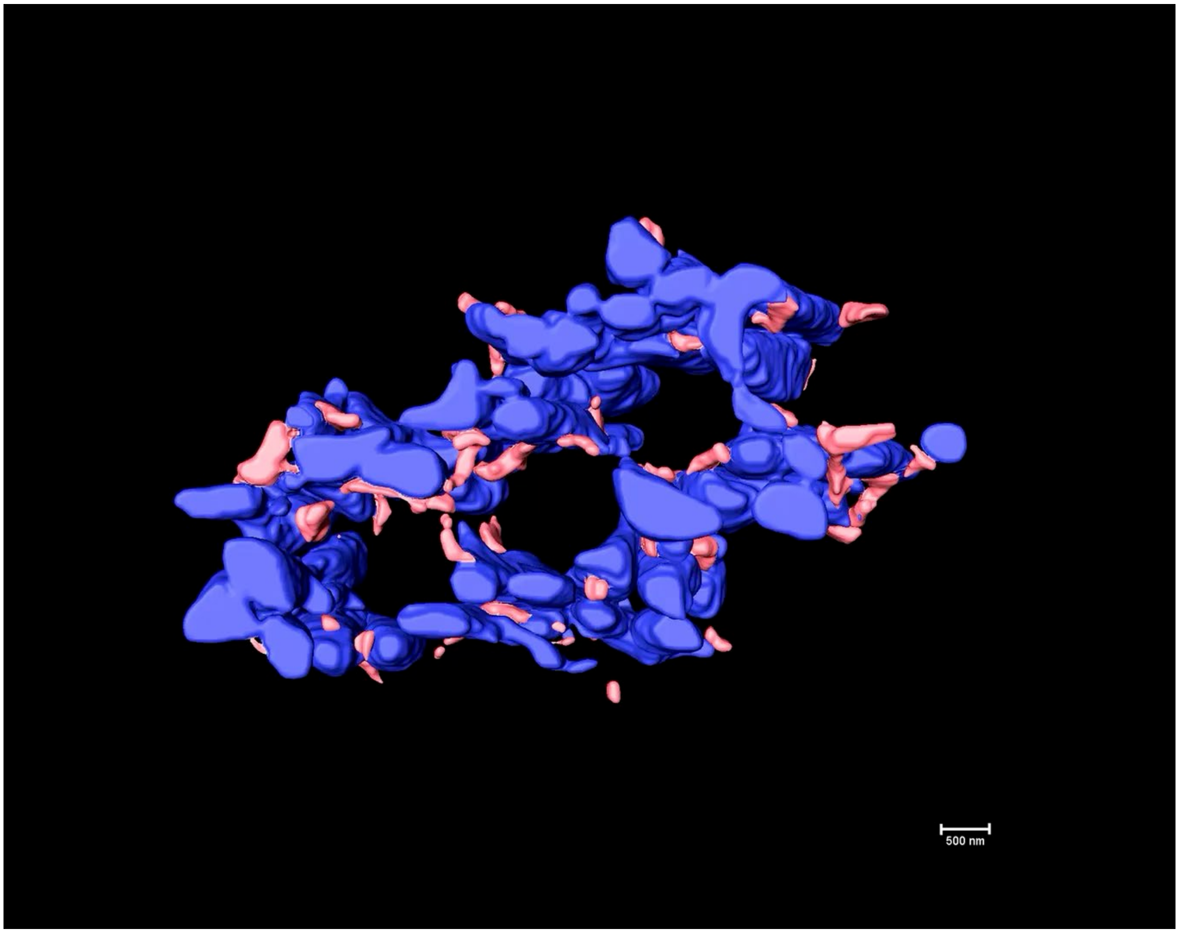


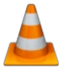

Media1 video 2.mp4

**Movie S2.**

Rotating three-dimensional reconstruction of the segmented compartments shown separately in ATF4-knockdown (ATF4 KD) *Drosophila* indirect flight muscle (Fig. 9E and 9F), with the ER and mitochondrial surfaces displayed in isolation. The model rotates through a full turn so that the distribution of ER (salmon) along each mitochondrion (blue) can be followed independently of the overlay (Fig. 9D).

.

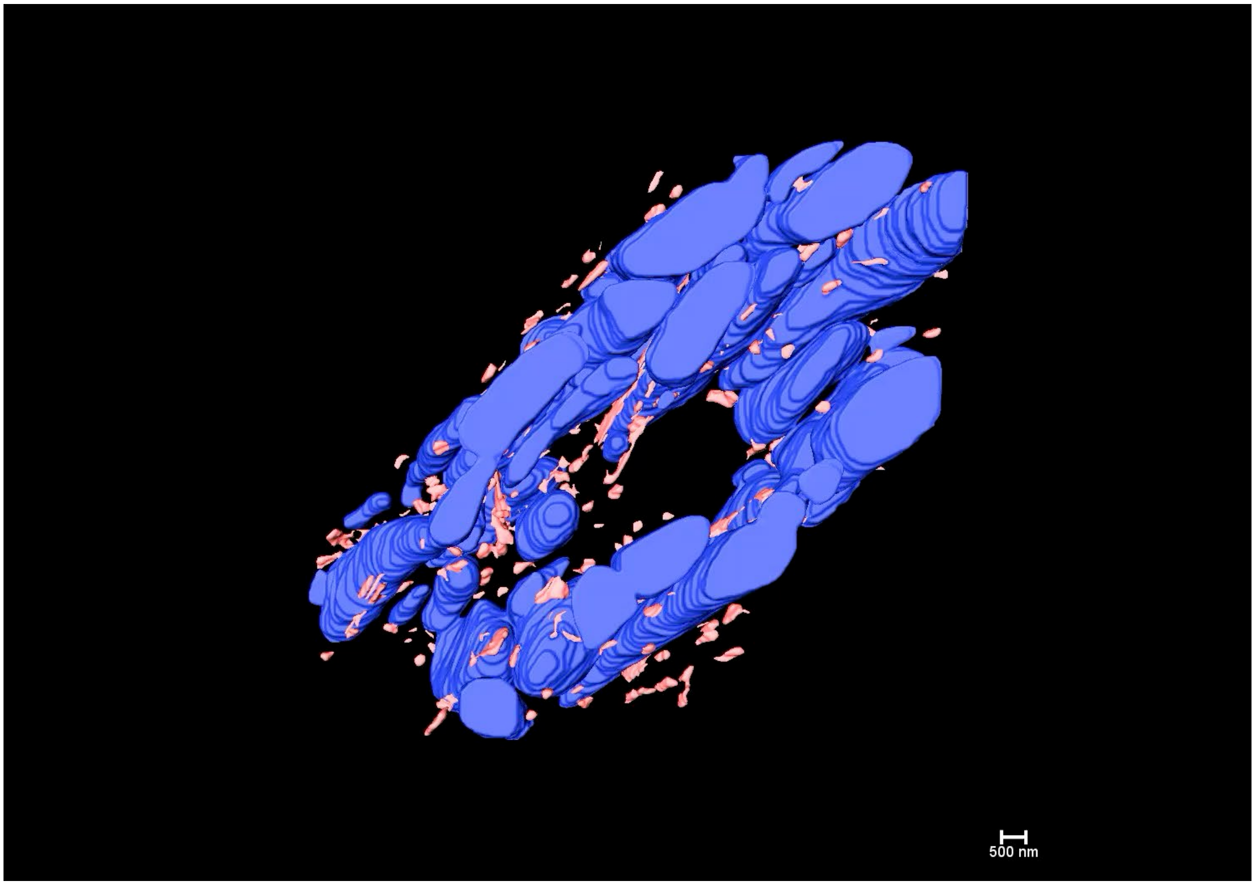


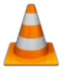

Media1 video 3.mp4

**Movie S3.**

Rotating three-dimensional reconstruction of the segmented compartments shown separately in ATF4-overexpressing (ATF4 OE) *Drosophila* indirect flight muscle (Fig. 9H and 9I), with the ER and mitochondrial surfaces displayed in isolation. The model rotates through a full turn so that the distribution of ER (salmon) along each mitochondrion (blue) can be followed independently of the overlay (Fig. 9G).
